# A class I KNOTTED1-like homeobox gene *PgKN1A* is a candidate for a gene regulating flowering time in pearl millet

**DOI:** 10.64898/2026.11.30.770135

**Authors:** Kota Kambara, Shashi Kumar Gupta, Daisuke Tsugama

## Abstract

Pearl millet (*Cenchrus americanus*; syn. *Pennisetum glaucum* (L.) R. Br.) is a food and forage crop mainly cultivated in semi-arid regions. Flowering time is an important agronomic trait in pearl millet, but its genetic and molecular basis remains poorly understood. To identify genes associated with flowering time in pearl millet, we conducted a genome-wide association study (GWAS) for days to flowering in 327 lines of the Pearl Millet Inbred Germplasm Association Panel (PMiGAP) using imputed genotype data. Polymorphisms significantly associated with flowering time were detected on chromosome 2 both near and within *PgKN1A*, which encodes a class I KNOTTED1-like homeobox protein homologous to maize KNOTTED1. In maize, KNOTTED1 was reported to regulate flowering by controlling the expression of a gene encoding a gibberellin-inactivating enzyme. Overexpression of *PgKN1A* in Arabidopsis delayed flowering, and gibberellic acid treatment partially rescued this delay in some overexpression lines. Expression of *GIBBERELLIN 2-OXIDASE 2* (*GA2OX2*), which encodes a gibberellin-inactivating enzyme, was upregulated in the overexpression plants, and PgKN1A bound to a fragment of the Arabidopsis *GA2OX2* promoter in vitro. Together, these results support the idea that *PgKN1A* is a candidate for a gene regulating flowering time in pearl millet and raise the possibility that PgKN1A regulates flowering time through modulation of gibberellin metabolism. These findings provide a basis for future molecular breeding to adjust flowering time in pearl millet.

## 1. Introduction

Pearl millet (*Cenchrus americanus*; syn. *Pennisetum glaucum* (L.) R. Br.) is a food and forage crop mainly cultivated in semi-arid regions of India and sub-Saharan Africa. In pearl millet, as well as in other crops, flowering time is an important agronomic trait. The optimal flowering time varies among growing regions depending on the length of the growing season (Vadez et al., 2012). Matching flowering time to seasonal rainfall is important in areas where pearl millet frequently experiences terminal drought, as water deficits during the post-flowering stage can substantially reduce grain yield (Bidinger et al., 1987; Vadez et al., 2012).

The first whole-genome sequence of pearl millet was reported in 2017, followed by an improved reference genome assembly in 2023 (Varshney et al., 2017; Ramu et al., 2023). Using these genomic resources, genome-wide association studies (GWASs) have identified genomic regions and candidate genes associated with various traits, including grain nutrient content, rhizosheath formation, and pigmentation of the shoot basal part (Pujar et al., 2020; de la Fuente Cantó et al., 2022; Kambara et al., 2024). Previous GWASs have also identified genomic regions associated with flowering time or candidates for genes regulating flowering time (Diack et al., 2020; Kambara et al., 2026c). However, genes regulating flowering time in pearl millet and the molecular mechanisms by which they act remain poorly understood. Identifying and functionally characterizing these genes can facilitate the targeted modification of flowering time through molecular breeding.

The Pearl Millet Inbred Germplasm Association Panel (PMiGAP) is a genetically diverse collection of inbred lines derived from landraces and improved cultivars from Africa and Asia, as well as parental lines of hybrids and genetic mapping populations (Sehgal et al., 2015). In this study, through a GWAS with the PMiGAP lines, we identified a class I KNOTTED1-like homeobox (KNOX) gene *PgKN1A* as a candidate for a gene regulating flowering time. Functional analyses using Arabidopsis suggest that PgKN1A delays flowering by modulating gibberellin (GA) metabolism, a mechanism previously reported for KNOTTED1 (KN1) in maize (Bolduc and Hake, 2009). These findings provide insights into flowering-time regulation and a basis for future molecular breeding in pearl millet.

## 2. Materials and methods

### 2.1. Plant materials and growth conditions

Seeds of the pearl millet lines were provided by the International Crops Research Institute for the Semi-Arid Tropics (ICRISAT, India). Pearl millet seeds were surface-sterilized with 70% (v/v) ethanol for 1 min, followed by a solution containing 50% (v/v) sodium hypochlorite and 0.05% (v/v) Tween-20 for 30 min. The sterilized seeds were sown on medium solidified with 1.5% (w/v) agar and grown at 30 °C under a 12-h light/12-h dark photoperiod for one week. Seedlings were then transferred to pots containing fertilized soil. Stem, leaf, and root tissues were collected from plants three weeks after sowing, whereas floral tissues were collected at the panicle emergence stage. These tissues were stored at −80 °C until RNA extraction. Arabidopsis ecotype Columbia-0 (Col-0) was used as the wild-type (WT) control. Arabidopsis seeds were surface-sterilized with 70% (v/v) ethanol for 1 min, followed by a solution containing 10% (v/v) sodium hypochlorite and 0.05% (v/v) Tween-20 for 15 min. The surface-sterilized seeds were sown on medium containing 0.8% (w/v) agar, 0.5× Murashige and Skoog (MS) basal salts (FUJIFILM Wako Pure Chemical Corporation, Osaka, Japan), 1.5% (w/v) sucrose, 0.5 g/L MES, and 0.05% (v/v) Plant Preservative Mixture (Plant Cell Technology, Washington, DC, USA), adjusted to pH 5.8. After stratification at 4 °C in darkness for 48 h, the seeds were transferred to 22 °C and grown under a 16-h light/8-h dark photoperiod. Two-week-old plants were transferred to rockwool cubes and grown under the same conditions for seed production and phenotypic analysis. For gibberellic acid (GA_3_) treatment, plants were watered with a solution containing 100 μM GA_3_ after transplantation.

### 2.2. Genome-wide association study

Whole-genome sequencing (WGS) data for 345 PMiGAP lines (Varshney et al., 2017) were downloaded from the National Center for Biotechnology Information (NCBI) Sequence Read Archive (SRA). These accession numbers are listed in Supplementary Table S1. The WGS reads were mapped to the Tift23D2B1-P1-P5 (Tift) reference genome assembly of pearl millet (Ramu et al., 2023) using Bowtie 2 v2.5.1 (Langmead and Salzberg, 2012). Single-nucleotide polymorphisms (SNPs) and short indels were called using minipileup v1.4b (https://github.com/lh3/minipileup) with default parameters to obtain genotypic data. Missing genotypes in the 345 PMiGAP lines were imputed using Beagle v5.4 (Browning et al., 2018) with a WGS-based reference panel comprising 21 pearl millet lines (Kambara et al., 2026b; Kambara et al., 2026c). Variants with a minor allele frequency (MAF) below 0.05 were excluded, leaving 2,748,047 polymorphisms for a GWAS. Phenotypic data for days to flowering during the rainy season (hereafter referred to as “days to flowering”) were obtained from the ICRISAT Genebank (https://genebank.icrisat.org/IND/Char_Pearlmillet?Crop=Pearl+millet), where the trait was listed as “days to flowering-rainy”. A GWAS was performed using the gaston package v1.6 (Dandine-Roulland and Perdry, 2018) in R. Associations were tested using a linear model with the first five principal components calculated from a genomic relationship matrix based on standardized genome-wide genotype data as covariates. The genome-wide significance threshold was determined using the method of Li and Ji (2005), implemented in the poolr package v1.2 (Cinar and Viechtbauer, 2022) in R, and was set at *P* < 1.41e−5. Manhattan plots were generated using the qqman package v0.1.9 (Turner, 2018) in R. For each major GWAS peak, genes located within ±1 Mb of the lead polymorphism were extracted, and their functional annotations based on Arabidopsis and rice orthologs were obtained from TGIF-DB (Tsugama and Takano, 2021). These genes were manually screened to identify candidates potentially involved in flowering-time regulation. Pairwise linkage disequilibrium (LD) among polymorphisms in the regions surrounding major association peaks was calculated and visualized as *r*² using LDBlockShow (Dong et al., 2021).

### 2.3. Cloning of *PgKN1A*

Total RNA was extracted from floral tissues of B863 using the NucleoSpin RNA Plant Kit (Macherey-Nagel, Düren, Germany). cDNA was synthesized from 1 μg of total RNA using PrimeScript IV 1st strand cDNA Synthesis Mix (Takara Bio, Kusatsu, Japan). The full-length coding sequence (CDS) of *PgKN1A* was amplified from the cDNA by PCR using KOD FX Neo (TOYOBO, Osaka, Japan). The primers were designed based on the predicted *PgKN1A* CDS (dpca2g094970.840) annotated in the Tift pearl millet reference genome assembly (Ramu et al., 2023). The PCR products were separated by agarose gel electrophoresis and purified using a FastGene Gel/PCR Extraction Kit (Nippon Genetics, Tokyo, Japan). The pBI121-35SMCS-GFP vector (Tsugama et al., 2012b) was linearized by inverse PCR. The purified PCR products were cloned into the linearized vector using In-Fusion Snap Assembly Master Mix (Takara Bio). The resulting construct, in which *PgKN1A* was out of frame with GFP, was designated pBI121-35S-PgKN1A. The primers used for PCR amplification and plasmid construction are listed in Supplementary Table S2.

### 2.4. Arabidopsis transformation

The pBI121-35S-PgKN1A construct was introduced into *Agrobacterium tumefaciens* strain EHA105. Arabidopsis was transformed using the *A. tumefaciens*-mediated floral dip method (Clough and Bent, 1998). T_1_ transformants were selected using kanamycin as described by Harrison et al. (2006). Among the kanamycin-resistant T_1_ transformants, those exhibiting a lobed-leaf phenotype were selected for further analysis. The expression of *PgKN1A* in the T_2_ progeny of these plants was examined by quantitative reverse transcription PCR (qRT-PCR) using leaves collected three weeks after sowing. T_2_ plants in which *PgKN1A* expression was confirmed were selected for further analysis and designated as *PgKN1A*-overexpressing (PgKN1A-ox) plants. Days to flowering were defined as the number of days after sowing until the first floral buds became visible. The fresh weight of whole plants was measured three weeks after sowing.

### 2.5. Sequence analysis of *PgKN1A*

WGS-derived genotype data for 21 pearl millet lines (Kambara et al., 2026c) were downloaded from figshare (Kambara et al., 2026b). Variants in the *PgKN1A* genomic region were examined for their potential effects on gene function. Genomic DNA was extracted from leaves of R102560 plants using the DNeasy Plant Mini Kit (Qiagen, Hilden, Germany). A fragment of *PgKN1A* spanning the 2-bp insertion site was amplified by PCR from each plant, and the resulting PCR products were subjected to Sanger sequencing. Three plants homozygous for the insertion were selected. Total RNA was extracted from stems of these selected plants, and cDNA was synthesized as described above. Based on WGS-derived genotype data for R102560, primers were designed to amplify the *PgKN1A* CDS. The CDS was amplified from the cDNA and subjected to Sanger sequencing to determine its sequence in R102560. The pGADT7-Rec vector (Takara Bio USA, Inc., Mountain View, CA, USA) was linearized with EcoRI-HF (New England Biolabs, Ipswich, MA, USA) and the CDS was amplified by PCR and cloned into the linearized vector using In-Fusion Snap Assembly Master Mix. The resulting construct was designated pGAD-PgKN1A-2. The primers used for PCR amplification and plasmid construction are listed in Supplementary Table S2. Conserved protein domains were predicted using the Batch CD-Search tool against the NCBI Conserved Domain Database (CDD) (Marchler-Bauer and Bryant, 2004; Marchler-Bauer et al., 2011).

### 2.6. Phylogenetic analysis

Amino acid sequences of previously identified KNOX proteins from Arabidopsis, rice, and maize were obtained from The Arabidopsis Information Resource (TAIR; Berardini et al., 2015), Rice Genome Annotation Project (RGAP), release 7 (Kawahara et al., 2013), and Gramene (Tello-Ruiz et al., 2018), respectively. These sequences were used as queries in BLASTP searches (Camacho et al., 2009) against the predicted protein sequences of pearl millet (Ramu et al., 2023), with an E-value cutoff of 1e−20, to identify putative homologs of these KNOX proteins in pearl millet. The identified pearl millet proteins and the KNOX proteins from Arabidopsis, rice, and maize were analyzed using NGPhylogeny.fr (Lemoine et al., 2019), with MAFFT (Katoh and Standley, 2013) for sequence alignment, BMGE (Criscuolo and Gribaldo, 2010) for alignment trimming, and PhyML (Guindon et al., 2010) for maximum-likelihood phylogenetic inference with 1,000 bootstrap replicates. Four pearl millet genes that clustered with *PgKN1A* in the phylogenetic tree were designated *PgKN1B* (dpca2g098780.840), *PgKN1C* (dpca2g098820.840), *PgKN1D* (dpca2g102560.840), and *PgKN1E* (dpca7g537570.840).

### 2.7. Gene expression analysis

The expression patterns of *PgKN1A*–*PgKN1E* were examined across the available pearl millet tissue and developmental-stage datasets using the Grass Expression Atlas (GExA; Kambara et al., 2026a). For qRT-PCR analysis, leaf tissues were collected from three-week-old Arabidopsis plants. For pearl millet, stem, leaf, and root tissues of B843 were collected from three-week-old plants, and floral tissues of B843 were collected at the panicle emergence stage. Stem tissues from B843 and the R102560 plants selected as described above were also used to compare *PgKN1A* expression levels between the two lines. All tissues were frozen and ground to a fine powder using a mortar and pestle. Total RNA was extracted as described above, and cDNA was synthesized from 1 μg of total RNA using PrimeScript IV 1st strand cDNA Synthesis Mix. Quantitative PCR was performed using a StepOne Real-Time PCR System (Thermo Fisher Scientific, Waltham, MA, USA) and TB Green Premix Ex Taq II (Tli RNaseH Plus) (Takara Bio). Relative expression levels were calculated using the comparative cycle threshold (Ct) method, with *UBQ5* and *PgEF1α* as internal control genes for Arabidopsis and pearl millet, respectively. The primer sequences for *UBQ5* and *PgEF1α* were taken from Tsugama et al. (2014) and Shivhare and Lata (2016), respectively. Primers used for the qRT-PCR are listed in Supplementary Table S2.

### 2.8. Yeast two-hybrid (Y2H) assays

The CDS of *PgKN1A* was amplified by PCR using pBI121-35S-PgKN1A as a template. The CDS of *PgKN1B* was amplified from cDNA derived from stems of pearl millet line B843, whereas those of *PgKN1C*, *PgKN1D*, and *PgKN1E* were amplified from cDNA derived from florets of B843. All PCR amplifications were performed using KOD FX Neo. Primers for amplifying the full-length CDSs of *PgKN1B*, *PgKN1C*, *PgKN1D*, and *PgKN1E* were designed using the gene annotations for the Tift genome assembly (Ramu et al., 2023). The pGADT7-Rec vector was linearized by inverse PCR, whereas pGBKT7 and pBridge (Takara Bio USA) were linearized by digestion with EcoRI (Takara Bio). The *PgKN1A* CDS was cloned into pGADT7-Rec and pGBKT7, yielding pGAD-PgKN1A and pGBK-PgKN1A, respectively. The CDSs of *PgKN1B*, *PgKN1C*, *PgKN1D*, and *PgKN1E* were cloned into pBridge, yielding pBridge-PgKN1B, pBridge-PgKN1C, pBridge-PgKN1D and pBridge-PgKN1E, respectively. All these cloning reactions were performed using In-Fusion Snap Assembly Master Mix. Primers used for the PCR amplification and plasmid construction are listed in Supplementary Table S2. The *Saccharomyces cerevisiae* strain AH109 (Takara Bio USA) was co-transformed with pGAD-PgKN1A and either pGBK-PgKN1A or one of the pBridge constructs described above. Combinations containing empty vectors were also examined as negative controls. After transformation, at least three colonies grown on synthetic dextrose (SD) medium lacking leucine and tryptophan (SD/−Leu/−Trp) were streaked onto SD/−Leu/−Trp medium and SD medium additionally lacking histidine (SD/−Leu/−Trp/−His) or both histidine and adenine (SD/−Leu/−Trp/−His/−Ade). Reporter gene activation was assessed based on yeast growth on SD/−Leu/−Trp/−His or SD/−Leu/−Trp/−His/−Ade as previously described (Tsugama et al., 2014).

### 2.9. Subcellular localization analysis

To generate an in-frame GFP fusion construct for *PgKN1A*, pBI121-35S-PgKN1A was digested with SpeI and SalI (Takara Bio). A double-stranded oligonucleotide prepared by annealing two complementary oligonucleotides was inserted into the digested plasmid to bring PgKN1A and GFP into the same reading frame. The resulting construct was designated pBI121-35S-PgKN1A-GFP. The *PgKN1A* CDS of R102560 was amplified by PCR using pGAD-PgKN1A-2 as a template and cloned into pBI121-35SMCS-GFP, linearized by digestion with SpeI, using In-Fusion Snap Assembly Master Mix. The resulting construct was designated pBI121-35S-PgKN1A-2-GFP. The oligonucleotide sequences and primers used for plasmid construction are listed in Supplementary Table S2. The GFP fusion constructs were individually introduced into onion epidermal cells together with pBS-35SMCS-mCherry (Tsugama et al., 2013) as a control, using a particle bombardment device (Tsugama and Takano, 2020; Tsugama, 2026). After bombardment, the cells were incubated at room temperature for 24 h, and GFP and mCherry fluorescence signals were observed as described by Tsugama and Takano (2020).

### 2.10. RNA-seq analysis

Total RNA was extracted from leaves of three-week-old WT and PgKN1A-ox plants (line #5) as described above. The RNA samples were submitted to Filgen, Inc. (Nagoya, Japan), where sequencing libraries were prepared and RNA-seq was performed using a NovaSeq X Plus platform (Illumina, San Diego, CA, USA). Approximately 6 Gb of paired-end sequence data were generated per sample with three biological replicates. The sequencing data were deposited in the DNA Data Bank of Japan (DDBJ) Sequence Read Archive (DRA) under BioProject accession number PRJDB45912. The RNA-seq reads were aligned to the Arabidopsis TAIR10 reference genome using STAR (Dobin et al., 2013). Gene-level read counts and transcripts per million (TPM) values were estimated using RSEM (Li and Dewey, 2011) based on the Araport11 gene annotation (Cheng et al., 2017). Differentially expressed genes (DEGs) between WT and PgKN1A-ox plants were identified using DESeq2 (Love et al., 2014). Genes with Benjamini-Hochberg-adjusted *P* values below 0.05 were considered DEGs. Gene Ontology (GO) enrichment analysis was performed separately for upregulated and downregulated DEGs using the clusterProfiler package (G. Yu et al., 2012) in R. GO terms were considered significantly enriched when they satisfied both the Benjamini-Hochberg-adjusted *P*-value and *q*-value thresholds of 0.05. Promoter sequences of DEGs, defined as the 1,000-bp regions upstream of the transcription start sites (TSSs), were extracted and subjected to motif enrichment analysis using HOMER (Heinz et al., 2010). The corresponding 1,000-bp promoter sequences of 2,000 randomly selected Arabidopsis genes were used as background.

### 2.11. Gel-shift assay

To produce glutathione S-transferase (GST)-tagged PgKN1A, the *PgKN1A* CDS was amplified by PCR using pBI121-35S-PgKN1A as a template. The pGEX-5X-1 vector (Cytiva, Little Chalfont, UK) was linearized with EcoRI-HF (New England Biolabs) and the PCR product was then cloned into the linearized vector using Gibson Assembly Master Mix (New England Biolabs). The resulting plasmid was introduced into *Escherichia coli* strain BL21(DE3). Transformants were cultured in LB medium at 37 °C until the OD□□□ reached 0.5, and protein expression was induced by adding isopropyl β-D-1-thiogalactopyranoside (IPTG) to a final concentration of 0.3 mM. The cells were further incubated at 28 °C for 2 h, harvested by centrifugation, and resuspended in 1× Tris-buffered saline (TBS; 150 mM NaCl, 20 mM Tris-HCl, pH 7.5) containing 1 mg/mL lysozyme. The cell suspensions were frozen at −80 °C and thawed at room temperature three times. Recombinant DNase I (2.5 units) was then added, and the suspensions were incubated at room temperature for 20 min. After centrifugation, the supernatant was applied to Glutathione Sepharose 4B (Cytiva). The resin was washed three times with 1× TBS, and bound proteins were eluted with 20 mM reduced glutathione in 50 mM Tris-HCl (pH 8.0) according to the manufacturer’s instructions. The eluate was used as the purified GST-PgKN1A protein sample. Genomic DNA of Arabidopsis was extracted from leaves using the DNeasy Plant Mini Kit (Qiagen) and used as a template to amplify a 1-kb region upstream of the start codon of *GIBBERELLIN 2-OXIDASE 2* (*GA2OX2*; AT1G30040) by PCR. The pHIS2 vector (Takara Bio USA) was linearized with SacI-HF (New England Biolabs). The amplified fragments were then cloned into the linearized vector using In-Fusion Snap Assembly Master Mix. To prepare digoxigenin (DIG)-labeled DNA probes, 323-bp fragments of the cloned promoter region were amplified by PCR from the resulting plasmids using KOD FX Neo and PCR DIG Labeling Mix (Roche Diagnostics, Mannheim, Germany). For competition assays, equimolar amounts of complementary oligonucleotides were mixed, heated at 90 °C for 5 min, and gradually cooled to room temperature to generate a double-stranded DNA competitor. The competitor was used at a final concentration of 0.5 µM. Gel-shift assays were performed using purified GST-PgKN1A and DIG-labeled DNA probes as described previously (Tsugama et al., 2012a). GST alone was used as a negative control. Briefly, 20-µL reaction mixtures containing 4% (v/v) glycerol, 60 mM KCl, 10 mM Tris-HCl (pH 7.5), 4 µL of purified protein solution, 4 µL of probe solution, and 0 or 1 µL of competitor solution were incubated on ice for 30 min and subjected to electrophoresis on a 1% (w/v) agarose gel in 0.25× Tris-borate-EDTA (TBE) buffer. After electrophoresis, DNA was transferred from the gel to a Hybond-N+ membrane (GE Healthcare, Chicago, IL, USA) and fixed by UV irradiation at 254 nm for 5 min. The membrane was blocked with 3% (w/v) skim milk in Tween-TBS (TBS containing 0.1% (v/v) Tween-20), incubated with alkaline phosphatase-conjugated anti-digoxigenin Fab fragments (Roche Diagnostics), and washed three times with Tween-TBS. The membrane was then equilibrated in detection buffer (50 mM Tris-HCl, pH 8.8) for 2 min and treated with CDP-Star solution prepared by adding 10 µL of CDP-Star concentrate (Roche Diagnostics) to 1 mL of detection buffer. Chemiluminescent signals were detected using an ImageQuant LAS 4000 mini imager (GE Healthcare).

## 3. Results

### 3.1. A GWAS with genotype imputation identified *PgKN1A*

The genotype dataset derived from WGS data for 345 PMiGAP lines, originally generated at approximately 1.68× coverage in Varshney et al. (2017), contained 4,661,697 variants. However, 97.24% of genotype entries across these variants and lines were missing, and the mean density of non-missing genotypes per line was 69.09 genotypes/Mb (Table 1). To improve genotype completeness for a GWAS, we performed genotype imputation using the reference panel developed by Kambara et al. (2026c). The final imputed dataset contained 2,748,047 variants with no missing genotype calls. Although fewer variants were retained in this dataset, the mean density of non-missing genotypes per line increased from 69.09 to 1,478.04 genotypes/Mb (Table 1). Principal component analysis (PCA) of the genotype data did not reveal distinct genetic clusters (Supplementary Fig. S1a), consistent with the weak population structure previously reported for PMiGAP lines (Varshney et al., 2017). Of the 345 genotyped PMiGAP lines, 327 had days-to-flowering data, with values ranging from 33 to 152 days (Supplementary Fig. S1b). A GWAS using imputed genotypes for these lines revealed strong association peaks that were more localized than those observed with the pre-imputation genotype dataset (Fig. 1a and Supplementary Fig. S2). Given the increased genotype completeness, subsequent analyses focused on the GWAS results obtained using the imputed dataset.

**Fig. 1.**
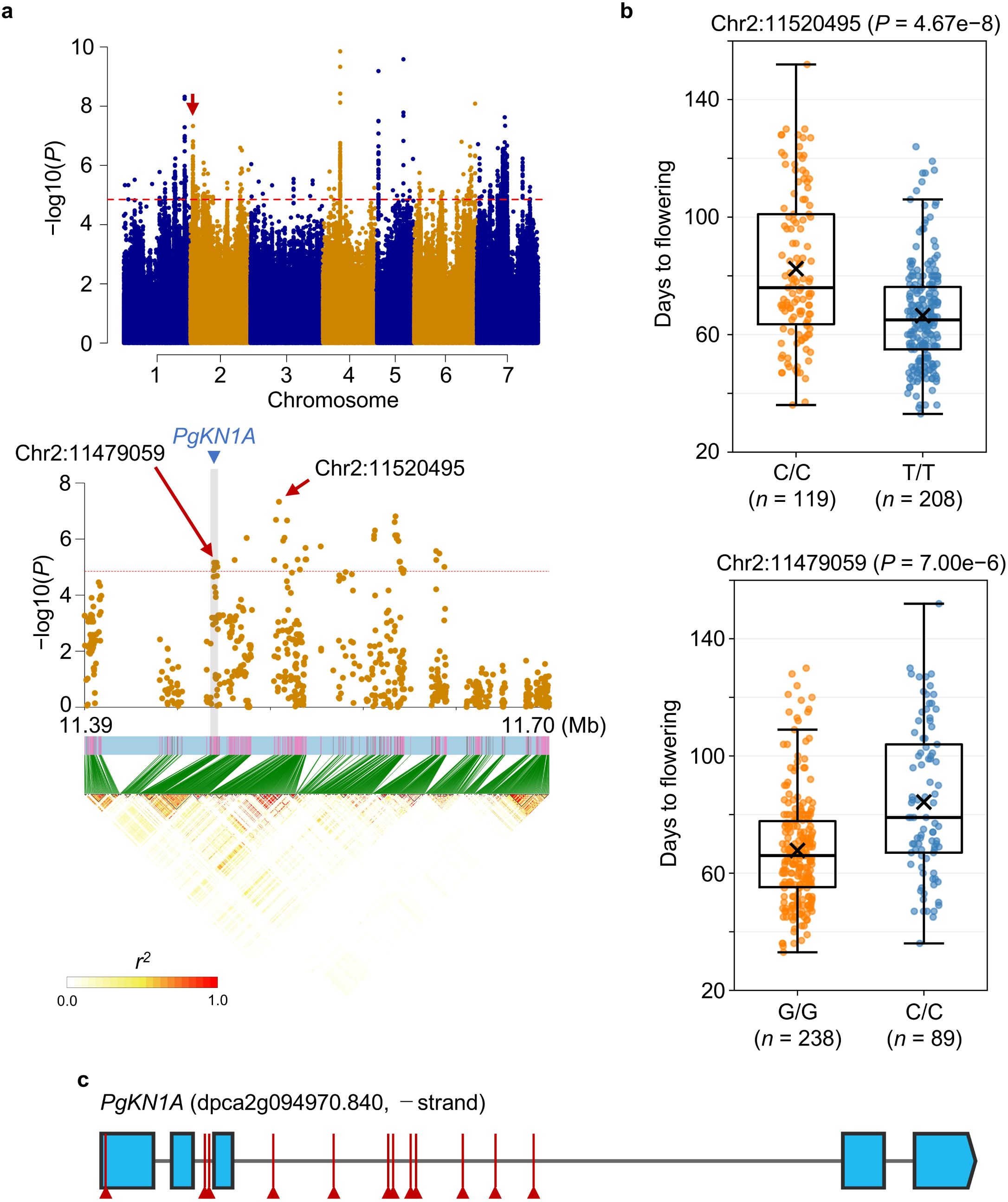
Identification of *PgKN1A* as a candidate for a gene regulating flowering time in pearl millet. (a) Manhattan plot for days to flowering (upper panel) and regional association plot with linkage disequilibrium (LD) around the chromosome 2 association peak (lower panel). The red dashed line indicates the genome-wide significance threshold at *P* = 1.41e−5. Red arrows indicate the lead single-nucleotide polymorphism (SNP) at Chr2:11,520,495 and the significant intronic SNP at Chr2:11,479,059. The blue triangle marks the position of *PgKN1A* (dpca2g094970.840). Pairwise LD is expressed as *r*². (b) Days to flowering by genotype at Chr2:11,520,495 (upper panel) and Chr2:11,479,059 (lower panel). The orange and blue boxes represent lines homozygous for the reference and alternative alleles, respectively. (c) Gene structure of *PgKN1A* (dpca2g094970.840) based on the Tift reference genome annotation. Blue boxes and black lines indicate coding regions and introns, respectively. Red lines and arrows indicate the positions of the 12 significant polymorphisms identified in the genome-wide association analysis shown in (a).

**Table 1.** Summary of genotype datasets of the 345 PMiGAP lines before and after imputation.

|  | Before imputation | After imputation |
|---|---|---|
| No. of markers | 4,661,697 | 2,748,047 |
| Marker density (markers/Mb)<sup>a</sup> | 2,507.29 | 1,478.04 |
| Mean density of non-missing genotypes per line (genotypes/Mb)<sup>b</sup> | 69.09 | 1,478.04 |
| Missing genotype rate (%) | 97.24 | 0.00 |

<sup>a</sup>Marker density was calculated by dividing the total number of markers by the combined length of chromosomes 1–7.
<sup>b</sup>Mean density of non-missing genotypes per line was calculated by dividing the number of non-missing genotypes in each line by the combined length of chromosomes 1–7 and then averaging across the 345 lines.

A polymorphism strongly associated with days to flowering was detected on chromosome 2 at 11,520,495 (Chr2:11,520,495; *P* = 4.67e−8) (Fig. 1a). This polymorphism was located near *dpca2g094970.840*, which encodes a protein with high amino acid sequence similarity to Arabidopsis KNOTTED1-LIKE FROM ARABIDOPSIS THALIANA (KNAT1; AT4G08150) and maize KN1 (Zm00001eb055920), both of which belong to the KNOX transcription factor family. The difference in average days to flowering was 16.0 days between the C/C and T/T genotype groups at Chr2:11,520,495 (Fig. 1b). Twelve additional polymorphisms significantly associated with days to flowering were detected within the gene region of *dpca2g094970.840*, including an intronic polymorphism at Chr2:11,479,059 (*P* = 7.00e−6) (Fig. 1c). For each of the 12 significant polymorphisms within *PgKN1A*, lines in the alternative (ALT) genotype group flowered later than those in the reference (REF) genotype group (Fig. 1b and Supplementary Fig. S3). In maize, loss of function of *KN1* was reported to accelerate the vegetative-to-reproductive transition (Bolduc and Hake, 2009). Together, these findings tempted us to characterize *dpca2g094970.840* as a candidate for a gene regulating flowering time in pearl millet.

### 3.2. Identification and characterization of *PgKN1A* and its homologs

Phylogenetic analysis based on the amino acid sequences of KNOX family proteins from pearl millet, Arabidopsis, rice, and maize placed dpca2g094970.840 in the same clade as class I KNOX proteins from Arabidopsis, rice, and maize. In particular, dpca2g094970.840 and four other pearl millet genes (dpca2g098780.840, dpca2g098820.840, dpca2g102560.840, and dpca7g537570.840) were grouped in a clade containing maize KN1 and Arabidopsis KNAT1 (Fig. 2). Based on their phylogenetic relationships, these five genes were designated *PgKN1A*, *PgKN1B*, *PgKN1C*, *PgKN1D*, and *PgKN1E*, respectively.

**Fig. 2.**
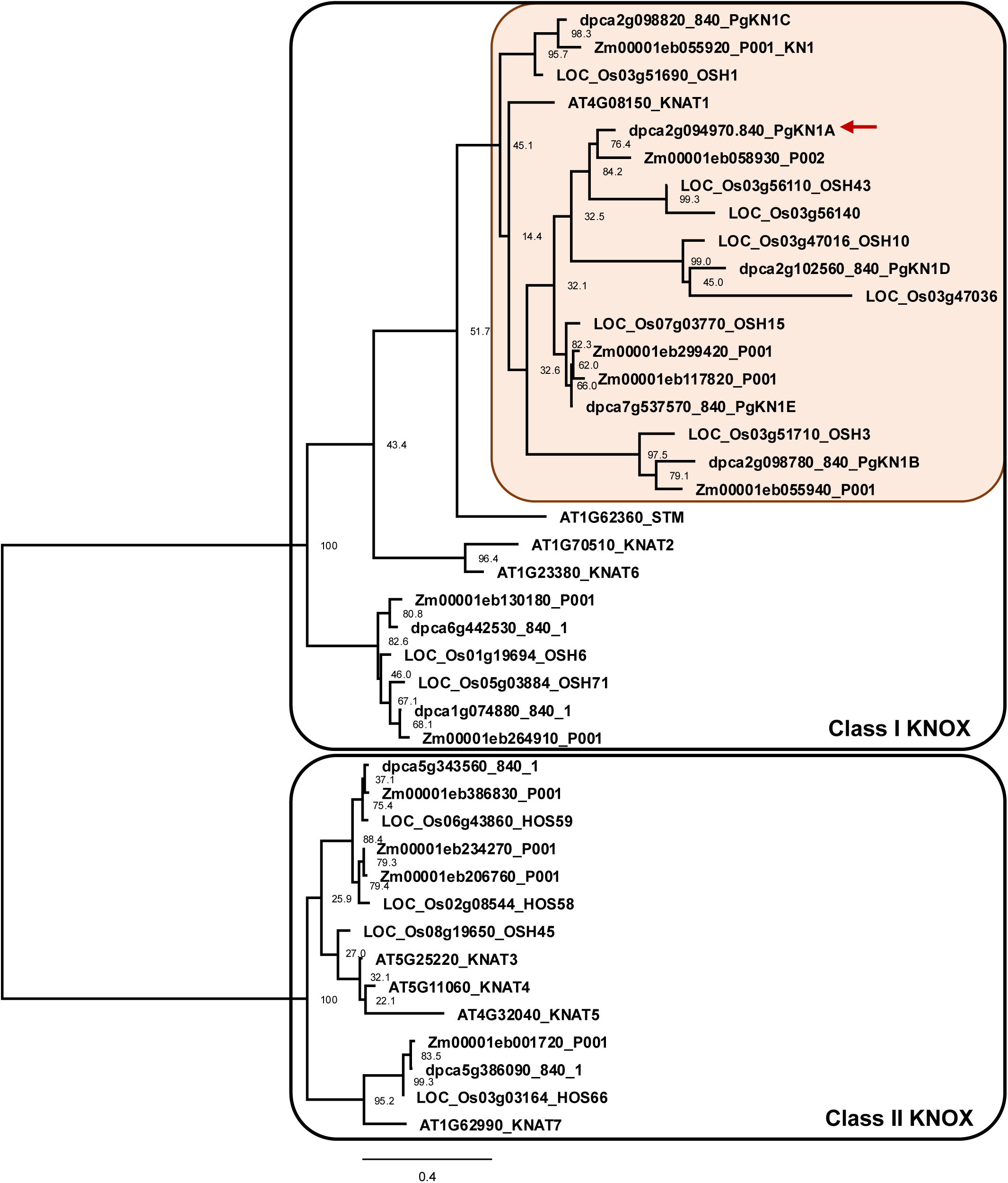
Maximum-likelihood phylogenetic tree of PgKN1A and its homologs. The tree was constructed using amino acid sequences of KNOTTED1-like homeobox (KNOX) proteins from pearl millet, rice, maize, and Arabidopsis. Numbers at the nodes indicate bootstrap support values (%). The black outlines delineate the class I and class II KNOX clades. The orange shading highlights the subgroup within class I that contains PgKN1A. The red arrow indicates PgKN1A (dpca2g094970.840).

The expression patterns of these five genes were next examined using the GExA expression database (Kambara et al., 2026a). Although their expression patterns varied among tissues, all five genes showed relatively high expression in stem samples (Supplementary Fig. S4). We further examined their tissue-specific expression by qRT-PCR. *PgKN1A* was strongly expressed in stems and florets (Fig. 3a). Similar expression patterns were observed for *PgKN1B*, *PgKN1C*, and *PgKN1E*, whereas *PgKN1D* showed the highest expression in leaves, despite also being expressed in stems and florets (Supplementary Fig. S5). To examine the subcellular localization of PgKN1A, it was expressed as a GFP-fused protein in onion epidermal cells. GFP signals were detected in both the nucleus and cytoplasm (Fig. 3b), consistent with previous reports on maize KN1 (Kim et al., 2002) and rice class I KNOX proteins (Kuijt et al., 2004). In a Y2H assay, PgKN1A, PgKN1B, PgKN1C, PgKN1D, and PgKN1E enabled yeast cells to grow on selection medium when co-expressed with PgKN1A (Supplementary Fig. S6). These results suggest that PgKN1A can physically interact with itself and with its homologs.

**Fig. 3.**
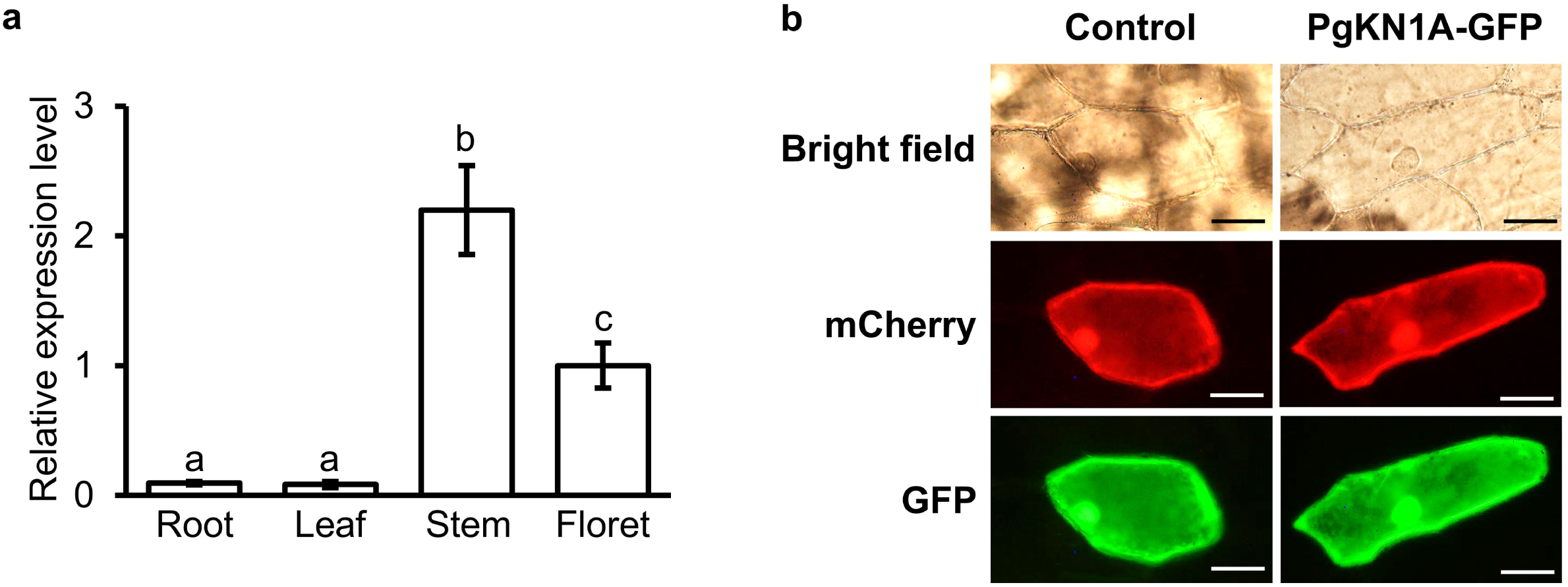
Expression of *PgKN1A* in different tissues and subcellular localization of PgKN1A. (a) Quantitative reverse transcription PCR (qRT-PCR) analysis of *PgKN1A* transcripts in roots, leaves, stems, and florets of B843. Relative expression levels were calculated using the comparative cycle threshold (Ct) method, with *PgEF1α* as the internal control gene and florets as the reference tissue. Values represent means ± standard error (SE) from three biological replicates (*n* = 3). Different letters indicate significant differences among tissues (Tukey-Kramer test, *P* < 0.05). **(b)** PgKN1A fused to GFP (PgKN1A-GFP) was transiently expressed in onion epidermal cells together with mCherry. GFP alone was used as the control. Bright-field images and fluorescence images of mCherry and GFP are shown. Scale bars = 50 μm.

### 3.3. Overexpression of *PgKN1A* delays flowering and reduces plant growth in Arabidopsis

To investigate the function of *PgKN1A*, seven transgenic lines of PgKN1A-ox Arabidopsis plants were generated. Expression of *PgKN1A* in these lines was confirmed by qRT-PCR (Supplementary Fig. S7). The PgKN1A-ox plants showed the lobed-leaf phenotype (Fig. 4a and Supplementary Fig. S8), consistent with previous studies that reported overexpression of Arabidopsis *KNAT1* or maize *KN1* in Arabidopsis caused lobed leaves (Lincoln et al., 1994). Under a 16-h light/8-h dark photoperiod, all seven PgKN1A-ox lines flowered later than WT plants (Fig. 4b). In addition, all seven lines had lower fresh weights than WT plants (Fig. 4c). In maize, KN1 was shown to regulate the expression of maize *ga2ox1* (hereafter referred to as *ZmGA2OX1*), which encodes a GA 2-oxidase that inactivates bioactive GAs, thereby reducing GA accumulation (Bolduc and Hake, 2009). To test the effect of exogenous GA_3_ on the PgKN1A-ox phenotypes, we grew the plants with 100 μM GA_3_. Under GA_3_-treated conditions, the days to flowering of two PgKN1A-ox lines (lines #4 and #7) were no longer significantly different from those of WT plants (Fig. 4d). Similarly, the fresh weights of four lines (lines #3, #4, #6, and #7) were no longer significantly different from those of WT plants (Fig. 4e). Furthermore, the difference in days to flowering between WT and PgKN1A-ox plants was significantly reduced by GA_3_ treatment in three of the seven lines (lines #2, #3, and #5; Supplementary Fig. S9). The difference in fresh weight between WT and PgKN1A-ox plants was also significantly reduced by GA_3_ treatment in four of the seven lines (lines #2, #3, #4 and #5; Supplementary Fig. S10). These results suggest that exogenous GA_3_ partially rescued the flowering delay and reduced growth associated with *PgKN1A* overexpression.

**Fig. 4.**
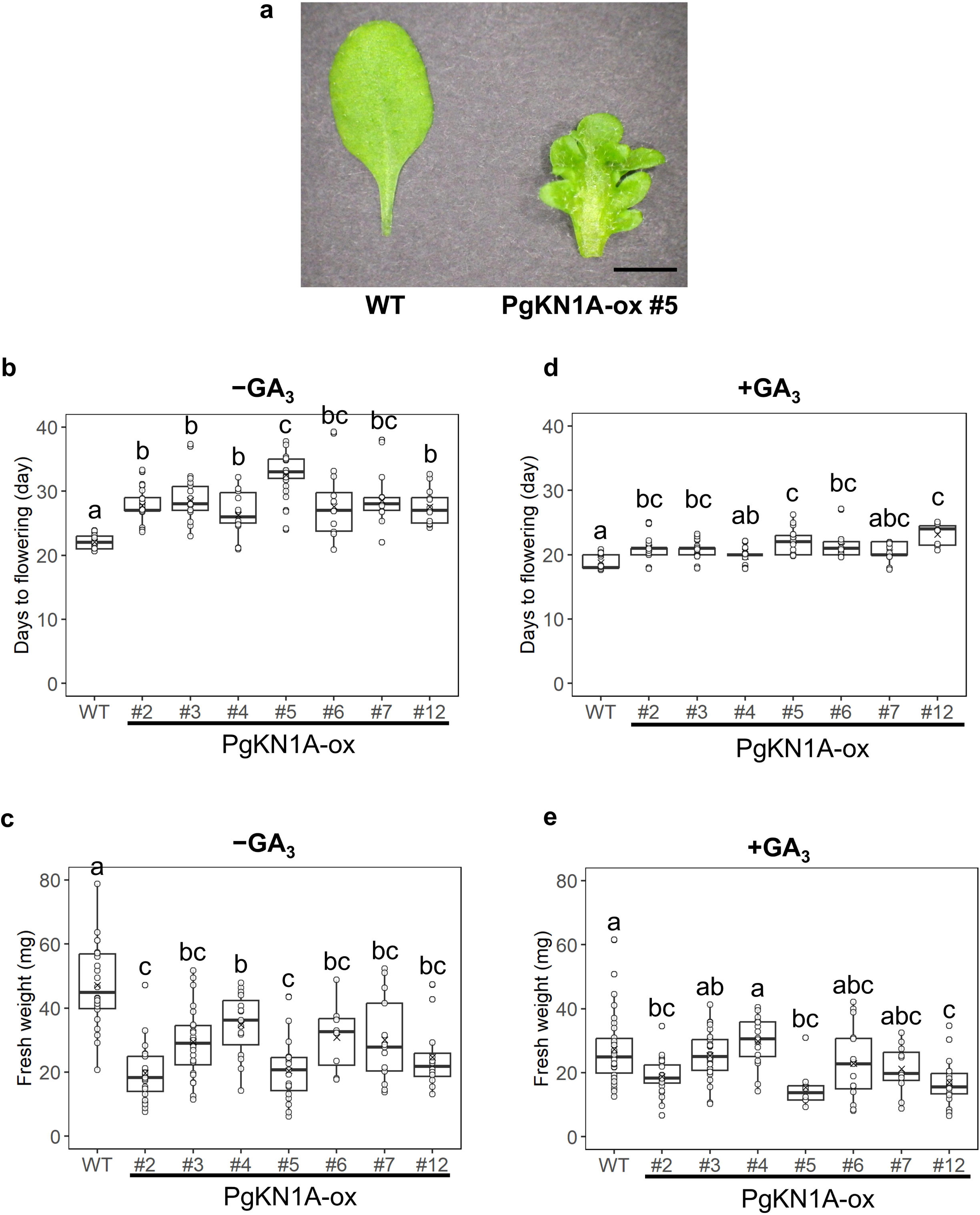
Phenotypes of Arabidopsis plants overexpressing *PgKN1A*. **(a)** Rosette leaf phenotypes of wild-type (WT) and *PgKN1A*-overexpressing (PgKN1A-ox, line #5) plants. Scale bar = 5 mm. **(b, d)** Days to flowering in WT and PgKN1A-ox plants grown in the absence (b) or presence (d) of 100 μM gibberellic acid (GA_3_). For WT and PgKN1A-ox lines #2, #3, #4, #5, #6, #7, and #12, sample sizes were *n* = 30, 28, 18, 14, 23, 12, 9, and 13 under −GA_3_ and *n* = 31, 17, 20, 13, 15, 14, 13, and 7 under +GA_3_, respectively. Different letters indicate significant differences among lines within each treatment (Games-Howell test, *P* < 0.05). **(c, e)** Fresh weight (mg) of whole plants three weeks after sowing. WT and PgKN1A-ox plants were grown in the absence (c) or presence (e) of 100 μM GA_3_. For WT and PgKN1A-ox lines #2, #3, #4, #5, #6, #7, and #12, sample sizes were *n* = 22, 23, 24, 15, 19, 8, 13, and 12 under −GA_3_ and *n* = 30, 24, 29, 16, 8, 15, 11, and 19 under +GA_3_, respectively. Different letters indicate significant differences among lines within each treatment (Tukey-Kramer test, *P* < 0.05). Circles in (b), (c), (d), and (e) represent individual plants.

### 3.4. Transcriptomic changes associated with *PgKN1A* overexpression and binding of PgKN1A to the *GA2OX2* promoter

To identify genes potentially regulated by PgKN1A, RNA-seq analysis was performed on PgKN1A-ox plants (line #5) and their transcriptomes were compared with those of WT plants. A total of 313 and 417 genes were upregulated and downregulated, respectively, in PgKN1A-ox plants compared with WT plants (Supplementary Table S4). GO enrichment analysis of the differentially expressed genes revealed that the GO term "floral meristem determinacy" was enriched among the upregulated genes, whereas "photosynthesis" and "chloroplast thylakoid membrane" were enriched among the downregulated genes (Supplementary Fig. S11).

*GA2OX2* (AT1G30040), which encodes a GA 2-oxidase, was upregulated in PgKN1A-ox plants (Fig. 5a and Supplementary Table S4). As KN1 directly regulates *ZmGA2OX1*, a homolog of *GA2OX2* in maize (Bolduc and Hake, 2009), we focused on *GA2OX2* as a potential target of PgKN1A. Motif enrichment analysis of the promoter regions of the upregulated genes identified an enriched motif containing the TGAC sequence, which has previously been reported to be recognized by class I KNOX proteins, including maize KN1 and rice OSH1 (Bolduc and Hake, 2009; Tsuda et al., 2011) (Fig. 5b). Five occurrences of TGAC or its reverse complement, GTCA, were identified within 500 bp upstream of the predicted TSS of *GA2OX2* (Supplementary Fig. S12). To examine whether PgKN1A binds to this promoter region, a gel-shift assay was performed using recombinant GST-fused PgKN1A (GST-PgKN1A) protein. GST-PgKN1A produced a shifted band with a 323-bp *GA2OX2* promoter probe containing TGAC motifs. The intensity of the shifted band decreased upon addition of an unlabeled competitor from the *GA2OX2* promoter containing two TGAC motifs (Fig. 5c). These results indicate that PgKN1A can bind to the *GA2OX2* promoter fragment in vitro. We further examined the promoter region of *PgGA2OX2* (dpca1g060190.840), a putative pearl millet homolog of Arabidopsis *GA2OX2*. Although the TGAC motifs in the Arabidopsis *GA2OX2* promoter were not conserved at corresponding positions in the *PgGA2OX2* promoter, five TGAC motifs were identified within 500 bp upstream of *PgGA2OX2* (Supplementary Fig. S12). These observations raise the possibility that PgKN1A also binds to the *PgGA2OX2* promoter.

**Fig. 5.**
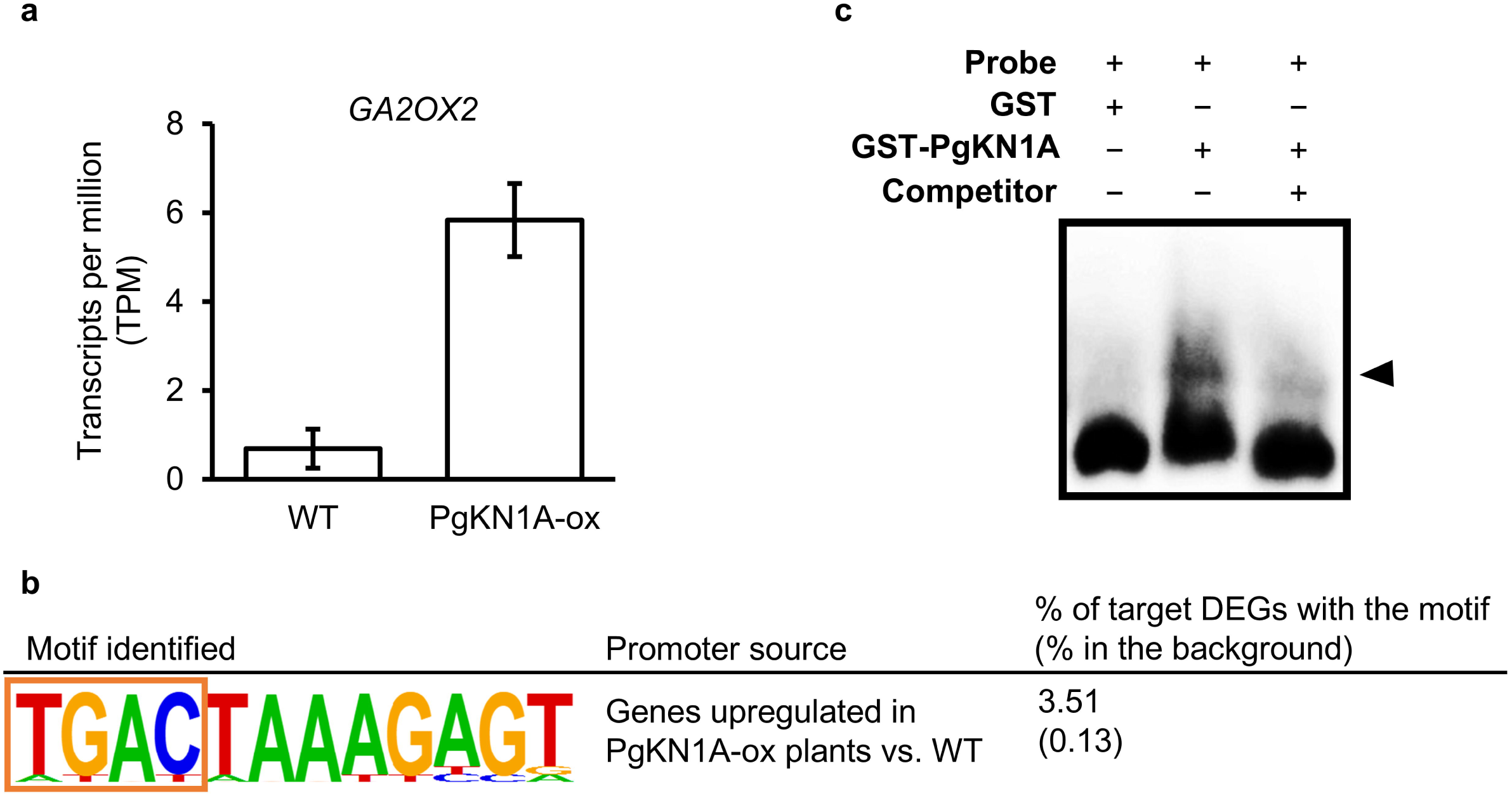
Upregulation of *GA2OX2* in PgKN1A-ox plants and binding of PgKN1A to the *GA2OX2* promoter. (a) Transcript abundance of *GA2OX2* (AT1G30040) in wild-type (WT) and PgKN1A-ox plants determined by RNA sequencing (RNA-seq) analysis. The y-axis indicates transcripts per million (TPM). Values represent means ± standard error (SE) from three biological replicates (*n* = 3). (b) A motif enriched in the promoters of genes upregulated in PgKN1A-ox leaves relative to WT leaves. The TGAC motif is boxed. (c) Binding of PgKN1A to the Arabidopsis *GA2OX2* promoter in vitro. A gel-shift assay was performed using purified glutathione S-transferase (GST)-fused PgKN1A (GST-PgKN1A) and a digoxigenin (DIG)-labeled fragment of the Arabidopsis *GA2OX2* promoter as the probe. An unlabeled 45-bp fragment of the *GA2OX2* promoter containing two TGAC motifs was used as the competitor. The presence (+) or absence (−) of GST, GST-PgKN1A, and the competitor is indicated above the gel. The arrowhead indicates the shifted DNA probe band observed in the presence of GST-PgKN1A. The assay was performed three times, and a representative image is shown.

### 3.5. Natural variation in *PgKN1A*

The 12 significant polymorphisms identified within the *PgKN1A* gene region were either intronic variants or synonymous substitutions in the coding sequence (Supplementary Table S3). Given the low sequencing depth of the PMiGAP WGS data (approximately 1.68×), the possibility that additional variants in *PgKN1A* had not been detected was considered. We therefore screened the *PgKN1A* region for additional variants that could affect gene function, using publicly available WGS-derived genotype data from a separate set of 21 pearl millet lines (28.41× sequencing depth) reported by Kambara et al. (2026b). This screen revealed that the line R102560 carried a 2-bp insertion in the coding region of *PgKN1A* exon 1. R102560 was also the only line among the 21 to carry all 12 ALT alleles associated with later flowering in the GWAS, with a heterozygous genotype at each site (Supplementary Fig. S13). This 2-bp insertion was not included in the PMiGAP genotype dataset used for the GWAS. It was predicted to cause a frameshift leading to a premature stop codon in the coding region (Supplementary Fig. S14a). A putative translation initiation codon was identified downstream of this premature stop codon (Supplementary Fig. S14a). If translation were initiated at this codon, the resulting protein would lack the first 84 amino acid residues of PgKN1A. We designated this predicted protein PgKN1A-2 (Supplementary Figs. S14b, c and S15). The region predicted to be absent from PgKN1A-2 contained six amino acid residues (TIKAKI) of the predicted KNOX1 domain and an LxLxL sequence matching the consensus sequence of the ethylene-responsive element binding factor-associated amphiphilic repression (EAR) motif, which mediates transcriptional repression (Ohta et al., 2001; Tiwari et al., 2004) (Supplementary Fig. S15). This putative EAR motif was present not only in PgKN1A cloned from B863 in this study but also in PgKN1A predicted from the publicly available B843 genome assembly (dpca2g104820.842) and from the Tift genome assembly. Sequence comparison of PgKN1A with other class I KNOX proteins showed that its putative EAR motif was conserved in the N-terminal regions of maize KN1 and rice OSH15 but not in those of rice OSH1 or Arabidopsis KNAT1 (Supplementary Fig. S15). The expression level of *PgKN1A* did not differ significantly between R102560 and B843, which does not carry the 2-bp insertion (Supplementary Fig. S16a). The fluorescence signal of PgKN1A-2-GFP was detected in both the nucleus and cytoplasm (Supplementary Fig. S16b). Prediction of the three-dimensional structures of PgKN1A and PgKN1A-2 using AlphaFold 3 (Abramson et al., 2024) showed two N-terminal α-helices in PgKN1A that were absent from the PgKN1A-2 model (Supplementary Fig. S17a). In the PgKN1A model, one of these helices included the six KNOX1 residues predicted to be absent from PgKN1A-2 (Supplementary Fig. S17b). Together, these results suggest that R102560, a line carrying the ALT alleles significantly associated with flowering time in the GWAS, has a 2-bp insertion in *PgKN1A* that could lead to the production of a protein lacking the N-terminal region containing a putative EAR motif and part of the KNOX1 domain.

## 4. Discussion

In this study, the class I KNOX gene *PgKN1A* was identified as a candidate for a gene regulating flowering time through a GWAS, and its overexpression delayed flowering in Arabidopsis (Fig. 1 and Fig. 4b). The involvement of class I KNOX genes in flowering has been reported in previous studies. In maize, *kn1* loss-of-function mutants accelerated the vegetative-to-reproductive transition (Bolduc and Hake, 2009). Conversely, delayed flowering was reported in tobacco plants overexpressing *KN1* (Sinha et al., 1993) and Arabidopsis plants overexpressing the apple class I KNOX gene *MdKNOX15* (Jia et al., 2021). In *Brassica napus*, plants overexpressing *BnaBPA03*, a homolog of Arabidopsis *KNAT1*, exhibited delayed flowering (Yu et al., 2024). The delayed flowering observed in PgKN1A-ox plants is consistent with these studies. In addition, PgKN1A-ox plants exhibited reduced fresh weight (Fig. 4c). Previous studies also have reported reduced plant growth in tobacco plants overexpressing maize *KN1* or rice *OSH1* (Sinha et al., 1993; Kusaba et al., 1998) and in Arabidopsis plants overexpressing apple *MdKNOX15* (Jia et al., 2021). These findings suggest that the physiological functions of these KN1 homologs are conserved.

In the PgKN1A-ox plants, the expression of *GA2OX2* was upregulated, and PgKN1A bound to a fragment of the *GA2OX2* promoter in vitro (Fig. 5). GA_3_ treatment partially rescued the delayed-flowering phenotype in some of the overexpression lines (Fig. 4d; Supplementary Fig. S9). In maize, KN1 was reported to bind to a TGAC-containing sequence in an intron of *ZmGA2OX1* and directly activate its expression (Bolduc and Hake, 2009). Similarly, MdKNOX15 was reported to bind to the promoter region of *MdGA2ox7*, which encodes a GA 2-oxidase, and activate its expression. In the same study, Arabidopsis plants overexpressing *MdKNOX15* exhibited reduced levels of GA□, a bioactive GA (Jia et al., 2021). Given that GA promotes the floral transition in Arabidopsis (Porri et al., 2012; S. Yu et al., 2012), these findings support the idea that PgKN1A delays flowering by promoting *GA2OX2* expression and thereby enhancing GA inactivation. However, the possibility that reduced growth contributed to delayed flowering in PgKN1A-ox plants should also be considered. In pearl millet, five TGAC motifs were found in the promoter region of *PgGA2OX2*. Together with our findings in Arabidopsis and previous studies, this observation raises the possibility that PgKN1A directly regulates *PgGA2OX2* expression and thereby influences GA metabolism and flowering time in pearl millet. Further studies are needed to determine whether PgKN1A regulates flowering time and *PgGA2OX2* expression in pearl millet.

A 2-bp insertion in the coding region of *PgKN1A* was identified in R102560, which carried the ALT alleles at all 12 polymorphic sites in *PgKN1A* associated with later flowering in the GWAS (Supplementary Figs. S13 and S14). This insertion could produce PgKN1A-2, a truncated form of PgKN1A lacking the N-terminal 84 amino acids, including a putative EAR motif and part of the predicted KNOX1 domain. In rice OSH15, deletion of the KNOX1 domain increased the transcriptional activation activity in a reporter assay (Nagasaki et al., 2001), suggesting that the KNOX1 domain restricts the transcriptional activation activity of OSH15. EAR motifs are known to be involved in transcriptional repression in plant transcription factors (Ohta et al., 2001). In Arabidopsis INDOLE-3-ACETIC ACID INDUCIBLE 17 (IAA17) and JASMONATE ZIM-DOMAIN 8 (JAZ8), N-terminal LxLxL sequences are reported to be important for their transcriptional repression activity (Tiwari et al., 2004; Shyu et al., 2012). Together, these findings raise the possibility that the lack of the EAR motif and part of the KNOX1 domain alters the transcriptional regulatory activity of PgKN1A-2. One possibility is that PgKN1A-2 has stronger transcriptional activation activity than PgKN1A, leading to enhanced expression of *PgGA2OX2* and delayed flowering in pearl millet. If the 2-bp insertion is also present in the PMiGAP population and is linked to these ALT alleles, this possibility could help explain the association between the ALT alleles and later flowering. However, it remains unclear whether the transcriptional regulatory activity of PgKN1A-2 differs from that of PgKN1A. Determining the frequency of this insertion and its association with flowering time in PMiGAP lines, together with comparing the effects of PgKN1A and PgKN1A-2 on *PgGA2OX2* expression and flowering time, would help clarify whether the 2-bp insertion contributes to the variation in flowering time in pearl millet.

PgKN1A interacted with itself and with PgKN1B–PgKN1E in Y2H assays (Supplementary Fig. S6). This is consistent with a finding that rice OSH15 interacts with itself and with other class I KNOX proteins, including OSH1 (Nagasaki et al., 2001). In addition, qRT-PCR analysis showed that *PgKN1A* and its homologs were mainly expressed in stems and florets (Fig. 3a and Supplementary Fig. S5). While *PgKN1A*, *PgKN1B*, *PgKN1C*, and *PgKN1E* showed low expression in leaves, *PgKN1D* was relatively highly expressed in leaves. In rice, the KNOX protein-encoding genes *OSH1* and *OSH15* were shown to function redundantly in shoot apical meristem formation (Tsuda et al., 2011). Similarly, *PgKN1A* and its homologs may have partially redundant functions while also playing distinct roles in different tissues.

Overall, in this study, *PgKN1A* was identified as a candidate for a gene regulating flowering time in pearl millet through a GWAS using the PMiGAP lines. Our findings provide insights into the regulation of flowering time in pearl millet and can contribute to future molecular breeding in pearl millet.

## Author contribution statement

K.K.: Conceptualization, Investigation, Formal analysis, Writing – original draft, Writing – review & editing. S.K.G.: Conceptualization, Resources, Writing – review & editing. D.T.: Conceptualization, Investigation, Supervision, Writing – review & editing.

## Data availability

The genotype data, GWAS results, and analysis scripts are available on figshare (Kambara et al., 2026d). The RNA-seq data generated in this study are available in the DNA Data Bank of Japan (DDBJ) Sequence Read Archive (DRA) under BioProject accession number PRJDB45912.

## Acknowledgements

We are grateful to ICRISAT for providing the pearl millet seeds for this study.

