## Supplementary Figures for "A class I KNOTTED1-like homeobox gene *PgKN1A* is a candidate for a gene regulating flowering time in pearl millet"

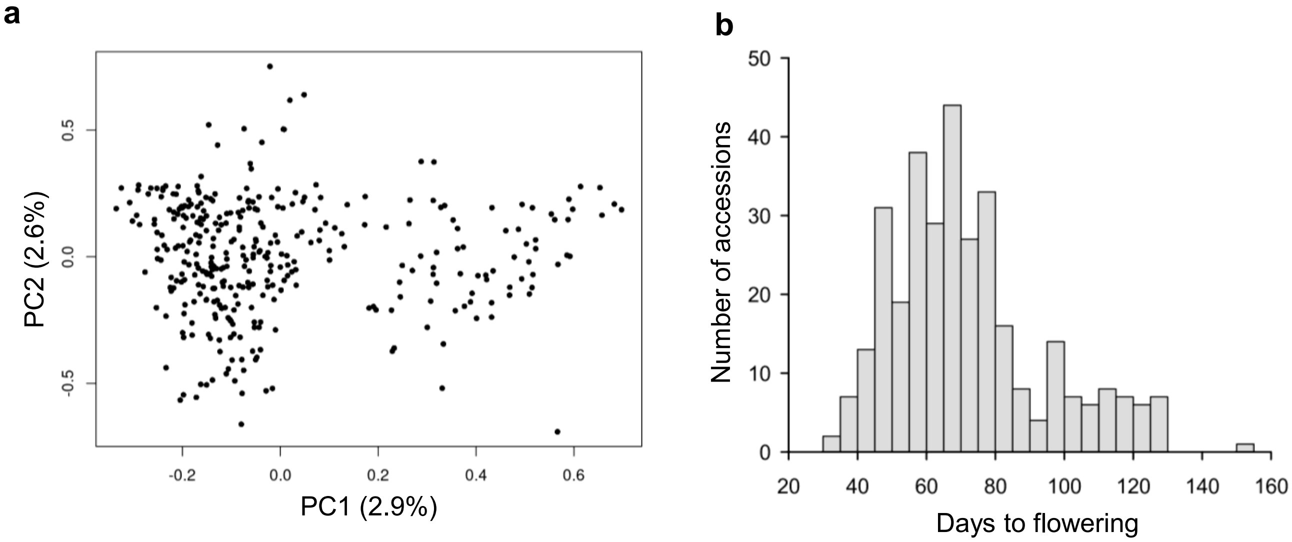


**Supplementary Fig. S1. Population structure and variation in days to flowering in pearl millet PMiGAP lines**.
(a) Principal component analysis (PCA) based on a genetic relationship matrix calculated from genome-wide single nucleotide polymorphism (SNP) genotypes for 345 PMiGAP lines. Each point represents one accession. Percentages on the axes indicate the proportion of variance explained by each principal component.
(b) Distribution of days to flowering during the rainy season for 327 accessions with available phenotypic data. Bars represent the number of accessions within 5-day intervals. Eighteen accessions with missing phenotypic data were excluded.

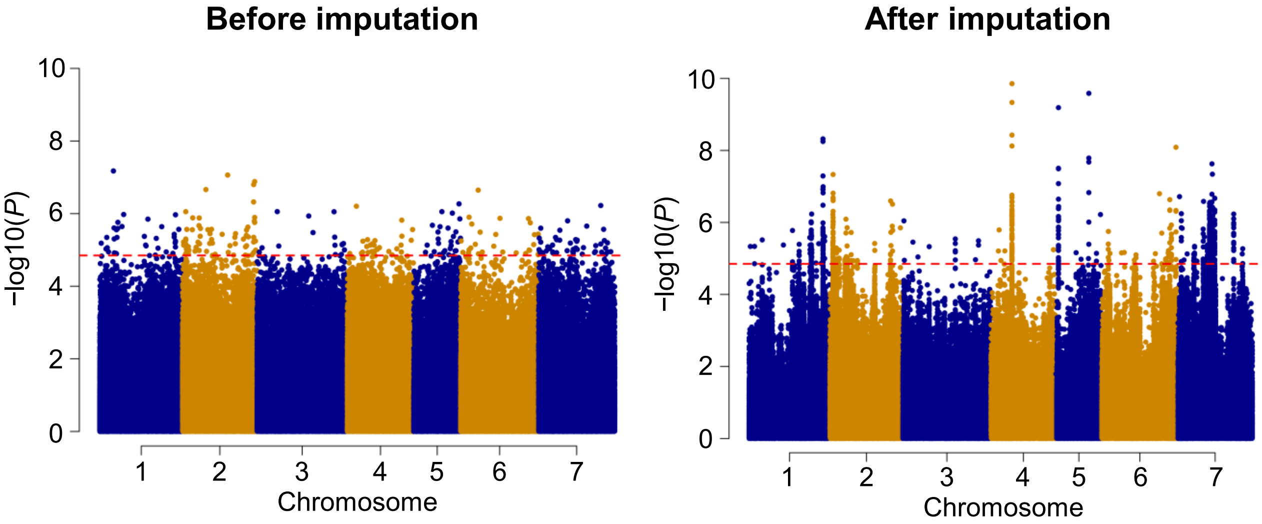


**Supplementary Fig. S2. GWAS results before and after genotype imputation**
Manhattan plots for days to flowering using the genotype datasets before imputation (left) and after imputation (right). The x-axis represents chromosome position, and the y-axis represents $-\log10(P)$. Red dashed lines indicate the genome-wide significance thresholds calculated based on the method of Li and Ji (2005), corresponding to $P <$ 1.42e−5 before imputation and $P <$ 1.41e−5 after imputation

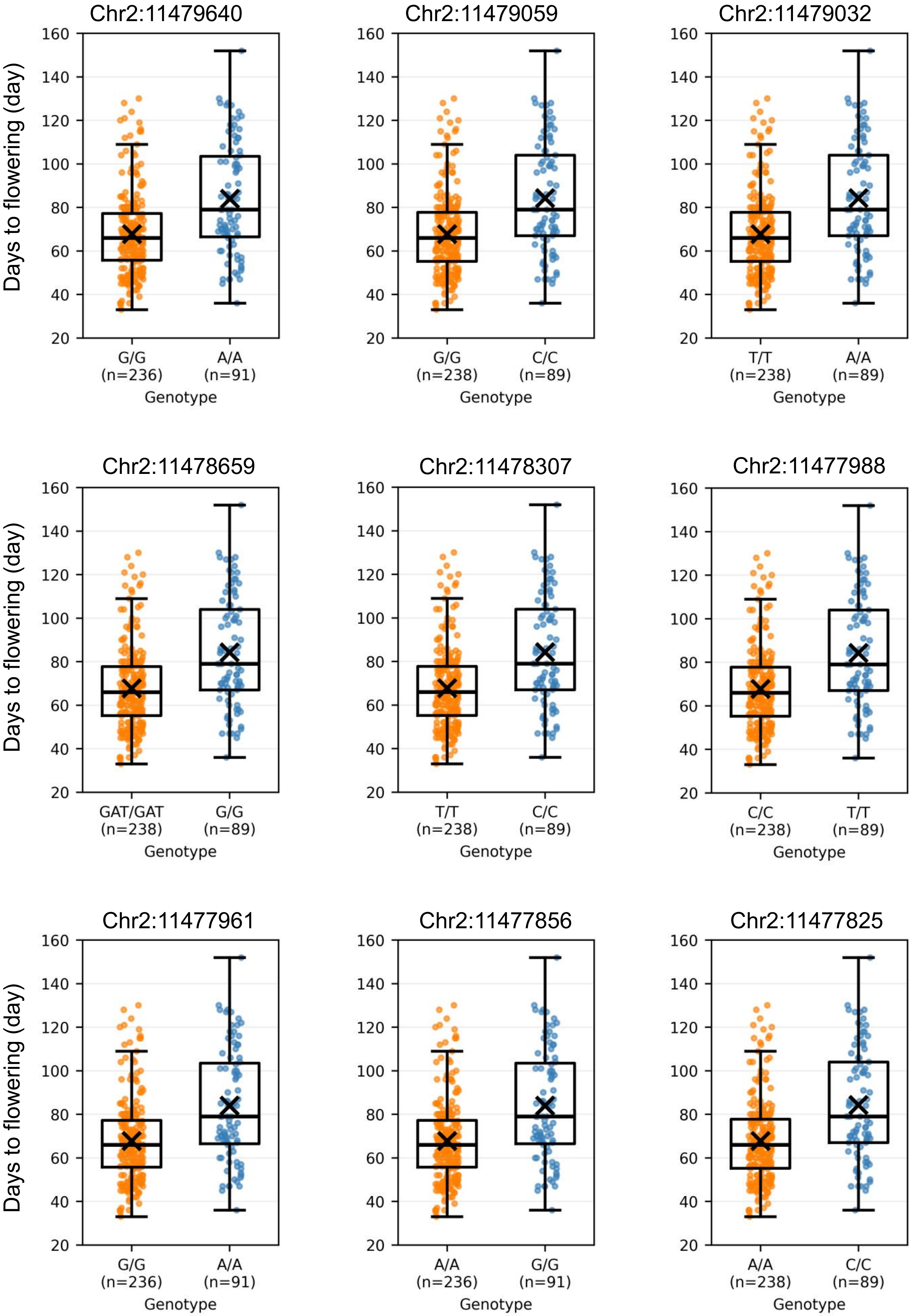

Days to flowering (day)
Chr2:11479640
160
140
120
100
80
60
40
20
G/G (n=236)
A/A (n=91)
Genotype
Chr2:11479059
160
140
120
100
80
60
40
20
G/G (n=238)
C/C (n=89)
Genotype
Chr2:11479032
160
140
120
100
80
60
40
20
T/T (n=238)
A/A (n=89)
Genotype
Days to flowering (day)
Chr2:11478659
160
140
120
100
80
60
40
20
GAT/GAT (n=238)
G/G (n=89)
Genotype
Chr2:11478307
160
140
120
100
80
60
40
20
T/T (n=238)
C/C (n=89)
Genotype
Chr2:11477988
160
140
120
100
80
60
40
20
C/C (n=238)
T/T (n=89)
Genotype
Days to flowering (day)
Chr2:11477961
160
140
120
100
80
60
40
20
G/G (n=236)
A/A (n=91)
Genotype
Chr2:11477856
160
140
120
100
80
60
40
20
A/A (n=236)
G/G (n=91)
Genotype
Chr2:11477825
160
140
120
100
80
60
40
20
A/A (n=238)
C/C (n=89)
Genotype

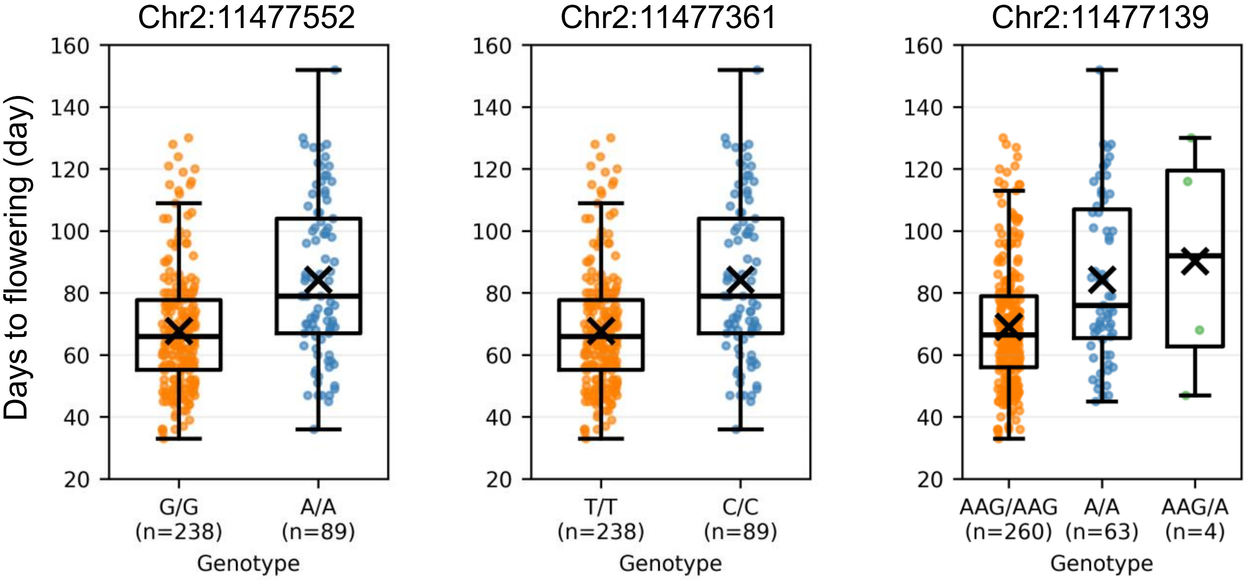


**Supplementary Fig. S3. Days to flowering by genotype at GWAS-significant polymorphisms within PgKN1A**. Days to flowering in 327 pearl millet lines grouped by genotype at each of the 12 significant polymorphisms within *PgKN1A* are shown. Genotypes are ordered from left to right as homozygous reference (orange), homozygous alternate (blue), and heterozygous (green, where present). Each point represents one line, and sample sizes (*n*) are indicated below the corresponding genotypes. Box plots are identical across sites where the homozygous reference and homozygous alternative groups contain the same respective sets of lines.

***PgKN1A* (dpca2g094970.840)**

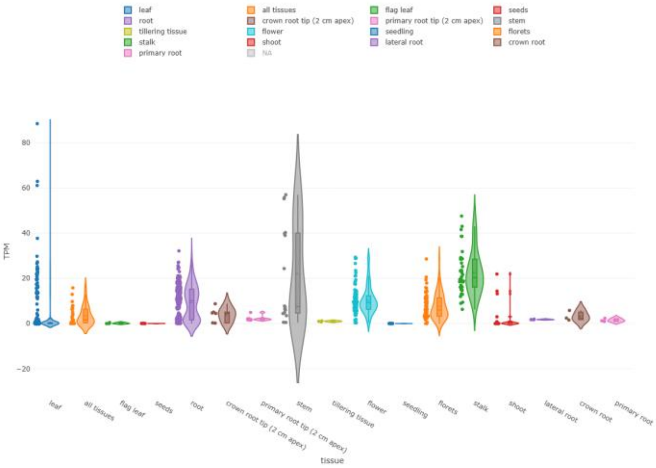


***PgKN1B* (dpca2g098780.840)**

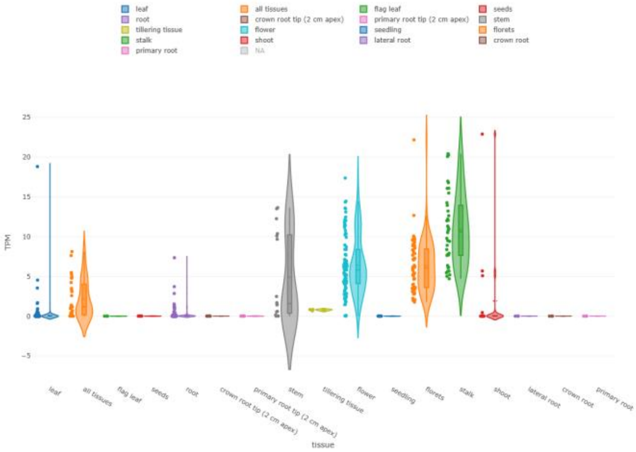


***PgKN1C* (dpca2g098820.840)**

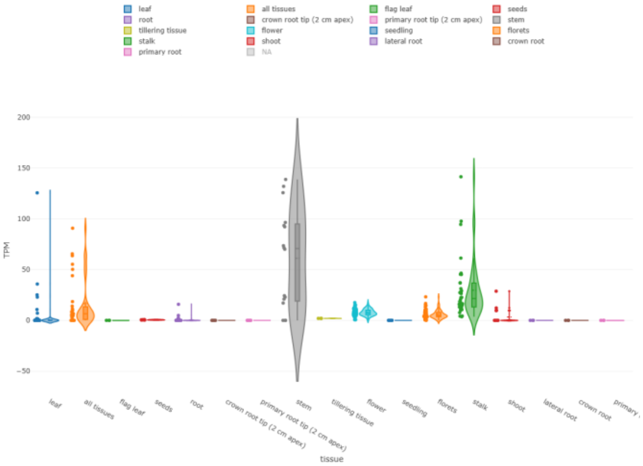


***PgKN1D* (dpca2g102560.840)**

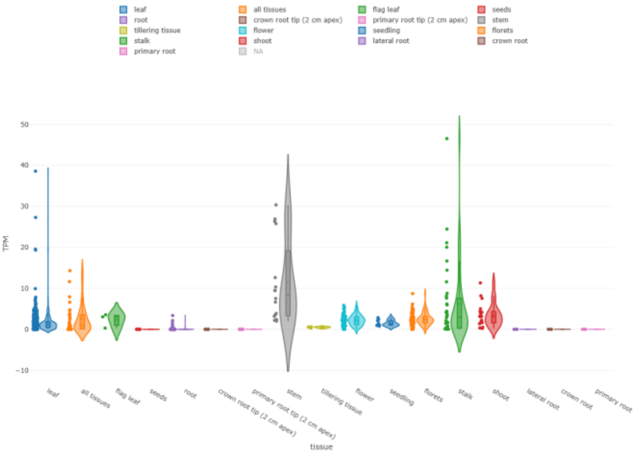


***PgKN1E* (dpca7g537570.840)**

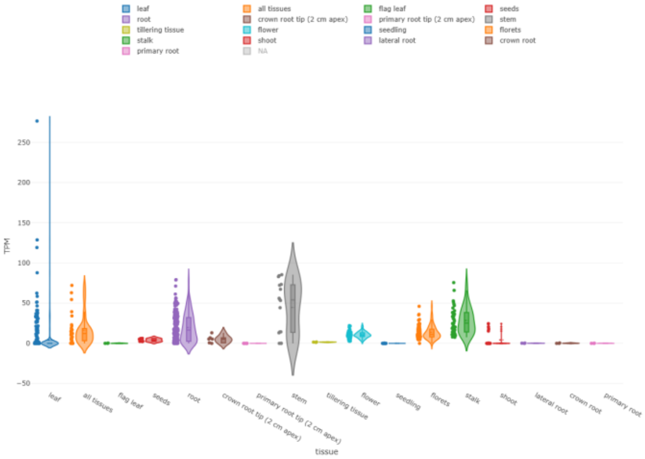


**Supplementary Fig. S4. Expression profiles of *PgKN1A*, *PgKN1B*, *PgKN1C*, *PgKN1D*, and *PgKN1E* in pearl millet tissues.**

Expression profiles of *PgKN1A* (dpca2g094970.840), *PgKN1B* (dpca2g098780.840), *PgKN1C* (dpca2g098820.840), *PgKN1D* (dpca2g102560.840) and *PgKN1E* (dpca7g537570.840) in the Grass Expression Atlas (GExA). Transcript abundance is shown as transcripts per million (TPM) across tissue categories. Individual points represent RNA-seq samples.

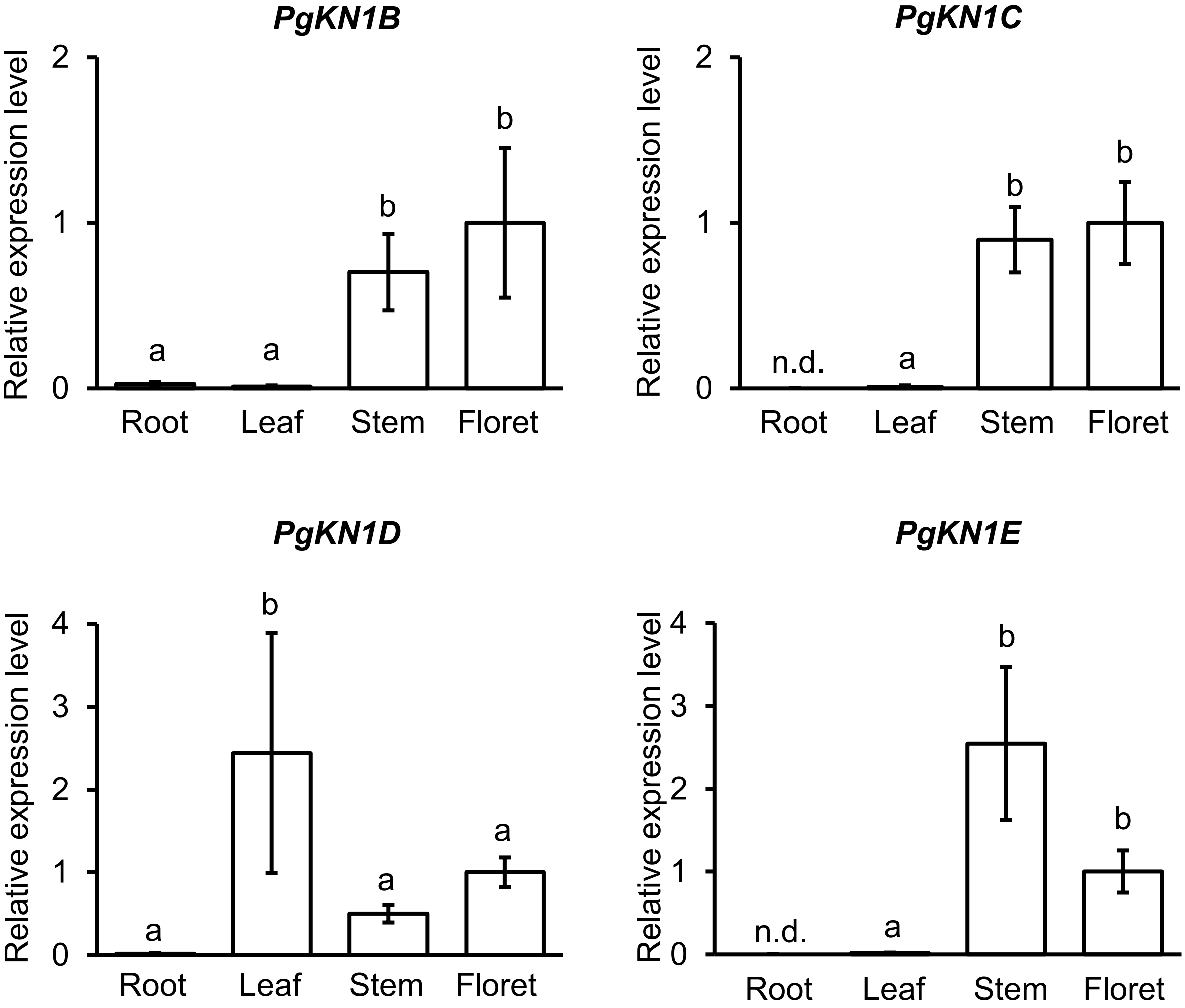



**Supplementary Fig. S5. Expression of *PgKN1B*, *PgKN1C*, *PgKN1D*, and *PgKN1E* in different tissues.** qRT-PCR analysis of *PgKN1B*, *PgKN1C*, *PgKN1D*, and *PgKN1E* in roots, leaves, stems, and florets of B843. Relative expression levels were calculated using the comparative cycle threshold method, with PgEF1α as the internal control gene and floret tissue as the reference. Data were obtained from three biological replicates ($n = 3$). Statistical significance was assessed using the Tukey–Kramer test ($P < 0.05$). Different letters indicate significant differences among tissues. Values represent means ± SE. No specific amplification was detected for *PgKN1C* or *PgKN1E* in roots (n.d.).

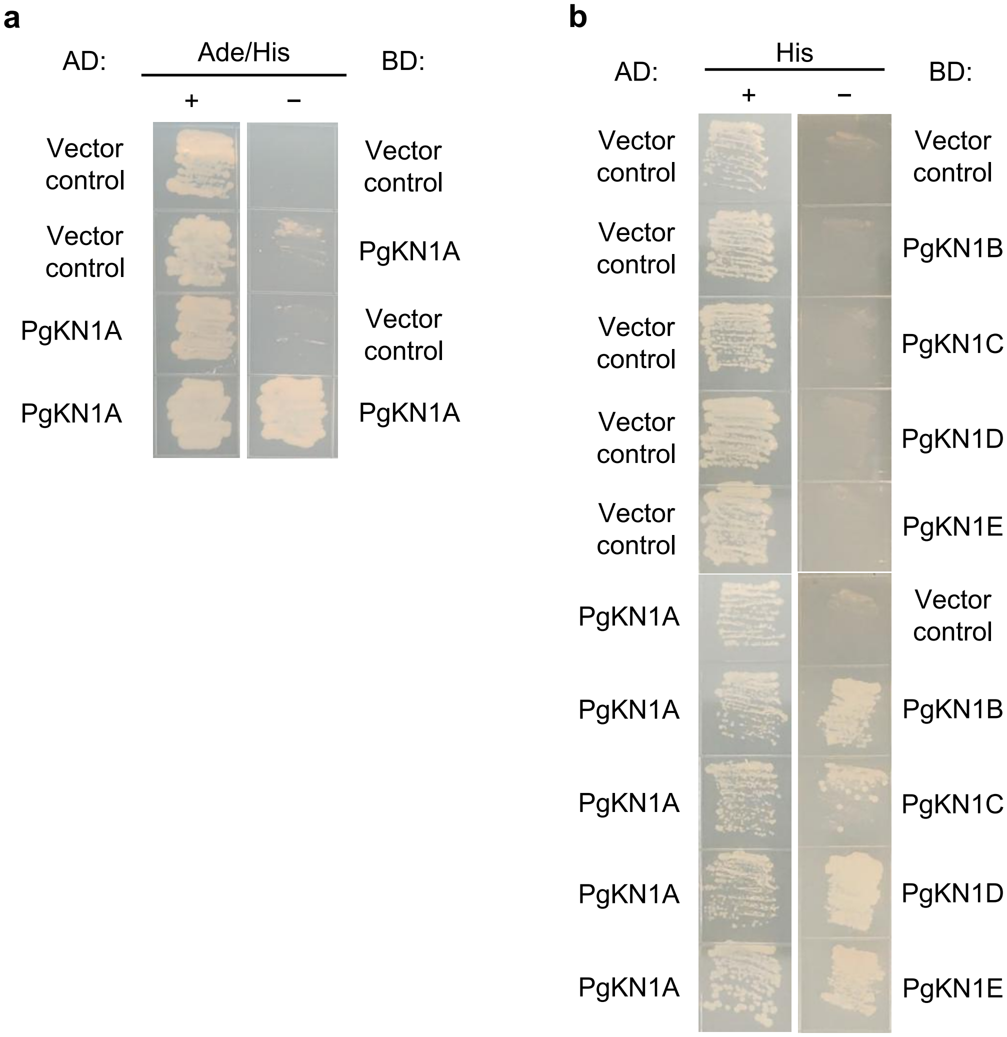



**Supplementary Fig. S6. PgKN1A self-interaction and interactions between PgKN1A and PgKN1B, PgKN1C, PgKN1D, and PgKN1E in yeast**

(a) PgKN1A was expressed as a fusion with the GAL4 activation domain (AD) or GAL4 DNA-binding domain (BD) in yeast strain AH109. Transformed yeast cells were grown on media containing (+) or lacking (−) adenine and histidine (Ade/His). (b) PgKN1A was expressed as a fusion with AD, whereas PgKN1B, PgKN1C, PgKN1D, and PgKN1E were individually expressed as fusions with BD in yeast strain AH109. Transformed yeast cells were grown on media containing (+) or lacking (−) histidine (His). In both panels, empty AD and BD vectors were used as negative controls (Vector control). For each combination of constructs, three independent colonies were assessed, and representative results are shown.

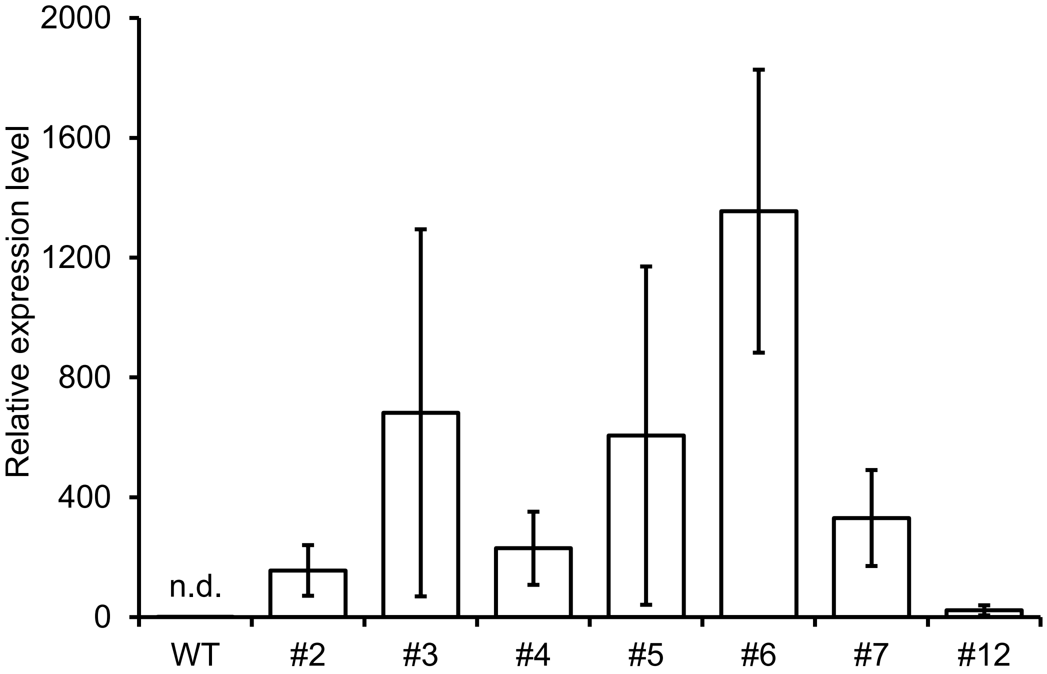


**Supplementary Fig. S7. Expression levels of *PgKN1A* in PgKN1A-ox lines.** Relative expression levels were calculated using the comparative cycle threshold method, with *UBQ5* as the internal control gene. Data were obtained from three biological replicates ($n = 3$). Values represent means ± SE. No specific amplification of *PgKN1A* was detected in wild-type (WT) plants (indicated by n.d.).

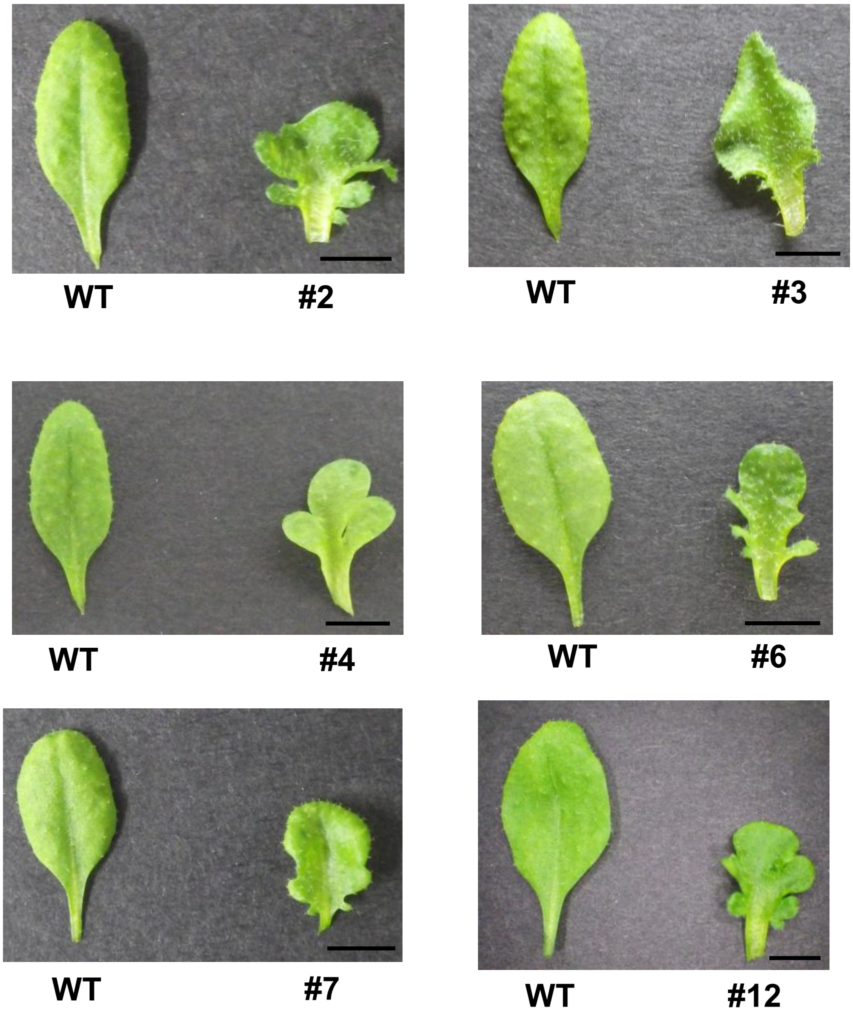


**Supplementary Fig. S8. Rosette leaf phenotypes of PgKN1A-ox plants.** Comparison of rosette leaf phenotypes between wild-type (WT) and PgKN1A-ox (lines #2, #3, #4, #6, #7, and #12) plants. Scale bars = 5 mm.

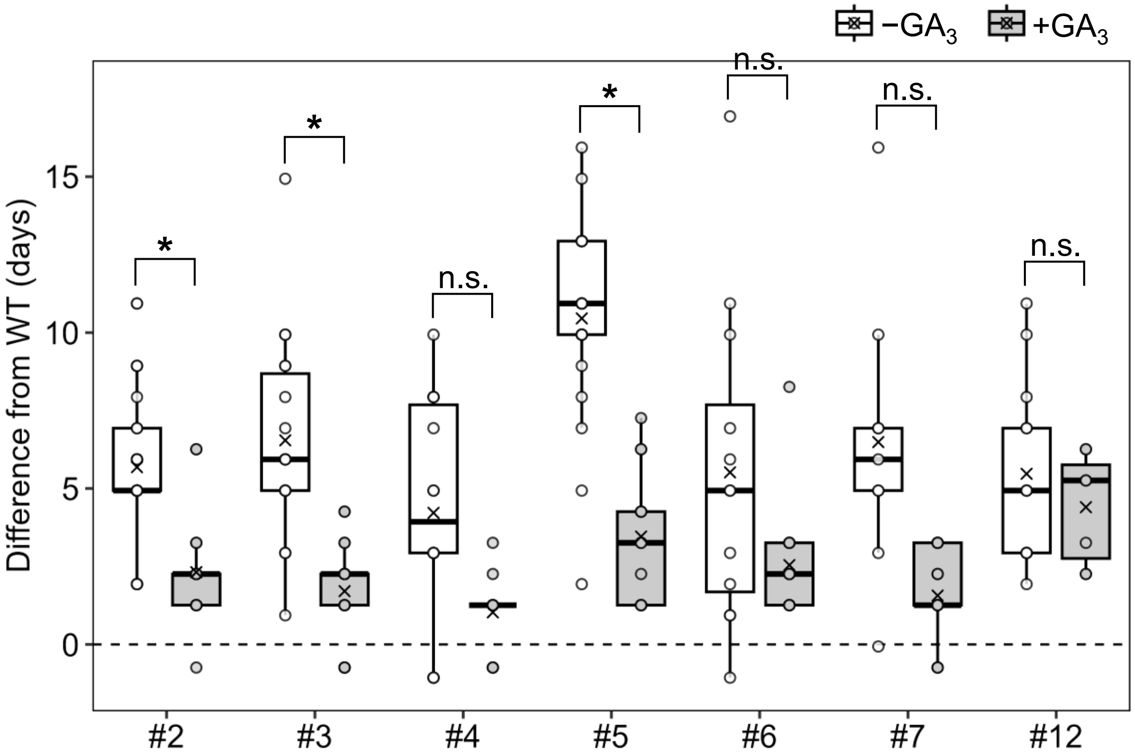


**Supplementary Fig. S9. Flowering delay relative to wild type in PgKN1A-ox lines in the absence and presence of $GA_3$**

Days to flowering were measured without $GA_3$ (−$GA_3$, white) or with 100 µM $GA_3$ (+$GA_3$, grey). For each PgKN1A-ox plant, the mean days to flowering of wild-type (WT) plants under the corresponding condition was subtracted from its observed value. The dashed horizontal line indicates the WT mean. Circles represent individual PgKN1A-ox plants, and crosses indicate means. For PgKN1A-ox lines #2, #3, #4, #5, #6, #7, and #12, sample sizes were n = 28, 18, 14, 23, 12, 9, and 13 under −$GA_3$ and n = 17, 20, 13, 15, 14, 13, and 7 under +$GA_3$, respectively. All 14 groups were compared using the Games-Howell test. For comparisons between −$GA_3$ and +$GA_3$ within each line, * indicates a significant difference ($P < 0.05$), and n.s. indicates no significant difference.

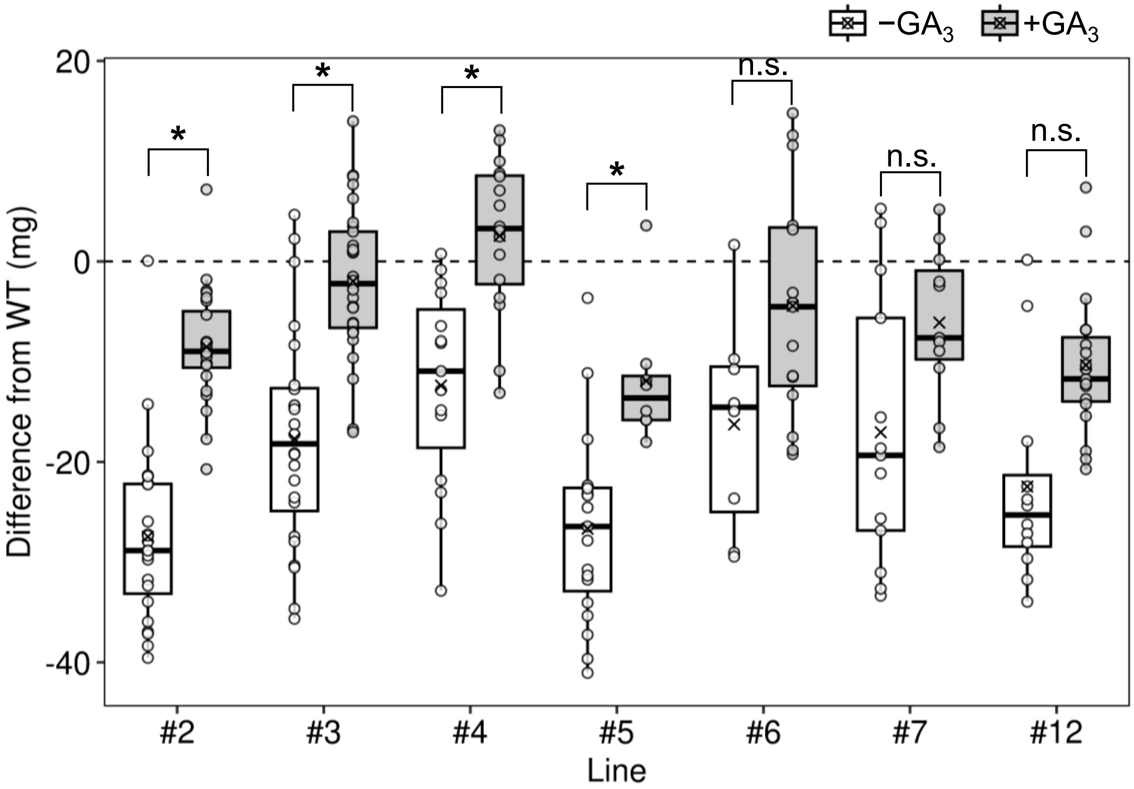


**Supplementary Fig. S10. Fresh weight relative to wild type in PgKN1A-ox lines in the absence and presence of $GA_3$**

Fresh weight was measured without $GA_3$ (−$GA_3$, white) or with 100 µM $GA_3$ (+$GA_3$, grey). For each PgKN1A-ox plant, the mean value of fresh weight (mg) of wild-type (WT) plants under the corresponding condition was subtracted from its observed value. The dashed horizontal line indicates the WT mean. Circles represent individual PgKN1A-ox plants, and crosses indicate means. For PgKN1A-ox lines #2, #3, #4, #5, #6, #7, and #12, sample sizes were n = 23, 24, 15, 19, 8, 13, and 12 under −$GA_3$ and n = 24, 29, 16, 8, 15, 11, and 19 under +$GA_3$, respectively. All 14 groups were compared using the Tukey-Kramer test. For comparisons between −$GA_3$ and +$GA_3$ within each line, * indicates a significant difference ($P < 0.05$), and n.s. indicates no significant difference.

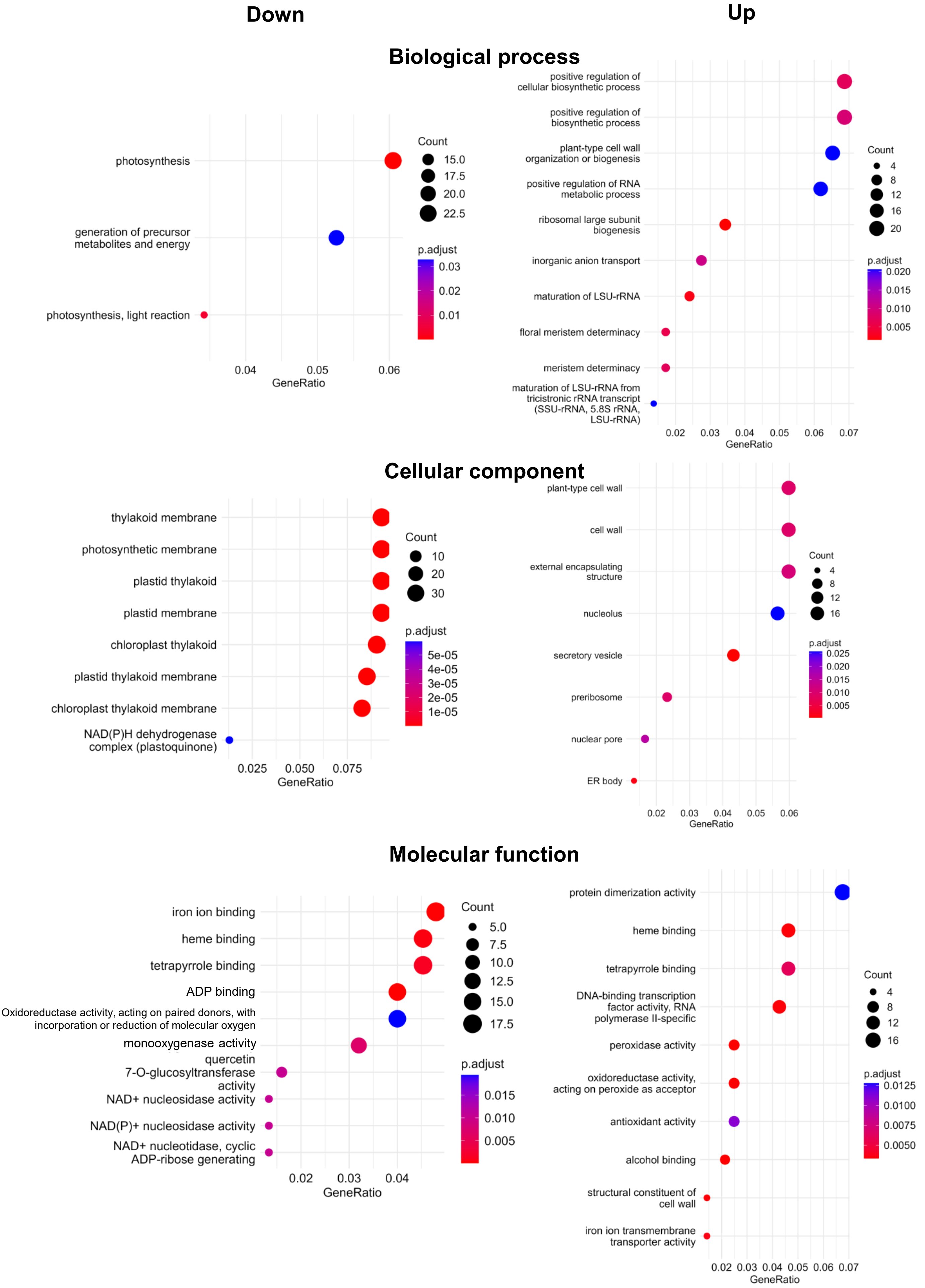

Down
Up
Biological process
photosynthesis
generation of precursor metabolites and energy
photosynthesis, light reaction
0.04 0.05 0.06
GeneRatio
Count
15.0
17.5
20.0
22.5
p.adjust
0.03
0.02
0.01
positive regulation of cellular biosynthetic process
positive regulation of biosynthetic process
plant-type cell wall organization or biogenesis
positive regulation of RNA metabolic process
ribosomal large subunit biogenesis
inorganic anion transport
maturation of LSU-rRNA
floral meristem determinacy
meristem determinacy
maturation of LSU-rRNA from tricistronic rRNA transcript (SSU-rRNA, 5.8S rRNA, LSU-rRNA)
0.02 0.03 0.04 0.05 0.06 0.07
GeneRatio
Count
4
8
12
16
20
p.adjust
0.020
0.015
0.010
0.005
Cellular component
thylakoid membrane
photosynthetic membrane
plastid thylakoid
plastid membrane
chloroplast thylakoid
plastid thylakoid membrane
chloroplast thylakoid membrane
NAD(P)H dehydrogenase complex (plastoquinone)
0.025 0.050 0.075
GeneRatio
Count
10
20
30
p.adjust
5e-05
4e-05
3e-05
2e-05
1e-05
plant-type cell wall
cell wall
external encapsulating structure
nucleolus
secretory vesicle
preribosome
nuclear pore
ER body
0.02 0.03 0.04 0.05 0.06
GeneRatio
Count
4
8
12
16
p.adjust
0.025
0.020
0.015
0.010
0.005
Molecular function
iron ion binding
heme binding
tetrapyrrole binding
ADP binding
Oxidoreductase activity, acting on paired donors, with incorporation or reduction of molecular oxygen
monooxygenase activity
quercetin 7-O-glucosyltransferase activity
NAD+ nucleosidase activity
NAD(P)+ nucleosidase activity
NAD+ nucleotidase, cyclic ADP-ribose generating
0.02 0.03 0.04
GeneRatio
Count
5.0
7.5
10.0
12.5
15.0
17.5
p.adjust
0.015
0.010
0.005
protein dimerization activity
heme binding
tetrapyrrole binding
DNA-binding transcription factor activity, RNA polymerase II-specific
peroxidase activity
oxidoreductase activity, acting on peroxide as acceptor
antioxidant activity
alcohol binding
structural constituent of cell wall
iron ion transmembrane transporter activity
0.02 0.03 0.04 0.05 0.06 0.07
GeneRatio
Count
4
8
12
16
p.adjust
0.0125
0.0100
0.0075
0.0050

**Supplementary Fig. S11. Gene Ontology (GO) enrichment analysis of differentially expressed genes in *PgKN1A*-ox plants.**
GO enrichment analysis was performed separately for genes upregulated and downregulated in PgKN1A-ox plants relative to wild-type (WT) plants. GO terms with both Benjamini–Hochberg-adjusted *P*-values and *q*-values below 0.05 were considered significantly enriched. Enriched GO terms are shown for three categories: biological process, cellular component, and molecular function. The left and right columns represent downregulated and upregulated genes, respectively. GeneRatio indicates the proportion of input genes associated with each GO term. Dot sizes represent the number of genes associated with each GO term (Count), and colors indicate adjusted *P*-values.

```
GA2OX2_AT1G30040_pro500           --------GACTTTATCGATGGGTTTTATCTTCAACAATATCTACGTAGGAATATATTTC
PgGA2OX2_dpca1g060190.840_pro500  GTGTGTGTAGTGTCTTCGTCATTGTACCTCGTCAGGAATCTGTCAACAGAAACATTATCC
                                              *  ***      *   ** ***  *** * *    ** ** **  * *

GA2OX2_AT1G30040_pro500           CTGT--AAAAGCATTTAGTC-ACGTTC-CTTATTATTAATATCTTTTTAATTTCAGTGAC
PgGA2OX2_dpca1g060190.840_pro500  GAGACGAAAAGCACCCAAAGGACGGACACTTATCATC--TCCCTCTCCGACCACATTGCA
                                    *   *******   *    ***  * ***** **   *  ** *   *   ** **

GA2OX2_AT1G30040_pro500           CTAAATATTAGATTGTGGGCTTGACAATATCCCTAATACTAAATAGTAGTGTTTTCTCTA
PgGA2OX2_dpca1g060190.840_pro500  CCGGCGGATCACTCCGGGACACGTTTCAATCCGTCGCATGGCTCGCTCCTGCCTCCCACA
                                  *       *   *   ** *  *     **** *   *        *  **  * *   *

GA2OX2_AT1G30040_pro500           CATATATT----TTGTATTTTCATTTTAACGAAAA--AAGAAATTTCATCAAAAGA-CTA
PgGA2OX2_dpca1g060190.840_pro500  TATCGATCAAGCCCGGATCTGCCTGCCGCCCTTAGCCAATTAGCACGAGAAAAGGGGCGA
                                   **  **       * ** * * *     *   *   **  *     *  *** *  * *

GA2OX2_AT1G30040_pro500           TAGCTTTTTCTTACATAAAGCATAACTTTATCTTGTACATTATAATCGTGAAATTGTTGA
PgGA2OX2_dpca1g060190.840_pro500  TGAACAGCTGTTGC-CAACGTCGCCCCCTCCCTCCCCTCTCGTT-TCGTATCCACTTTGG
                                  *       * ** *  ** *     *  *  **      *  *  ****       ***

GA2OX2_AT1G30040_pro500           AACATTTCGAGTCAAGAATTAATTAAGTAAAACTACGACCCGTGATTCTTTTCTTCCTTT
PgGA2OX2_dpca1g060190.840_pro500  GCCCCGCCGCCATGGCGCTCCCCTATATA----TACGAGCCATGAAGGCCTGCCACTCCC
                                    *    **         *    **  **    ***** ** ***     * *  *

GA2OX2_AT1G30040_pro500           GTCGACAATCCATACGCGTGAATACGTGATTAGTCAAATGTAAAATGCAAAAAGAAAAAA
PgGA2OX2_dpca1g060190.840_pro500  CCCACATGCACTCGAGCTCGAGC---TGACCAG-CGGCAGTGATCCGTCATCACTAGTAG
                                    *       *    **  **     ***  ** *    ** *   *  *  *  *  *

GA2OX2_AT1G30040_pro500           CATAAAACAGGACCATACCAATACCATATTCTCACTATACCAA-CTTCGATTTCATAAAC
PgGA2OX2_dpca1g060190.840_pro500  CTCATCATAGGGAGA-GCTACGGTTGTACTCCCTCCGATCCGATCCTCTGCTCGCCGTAC
                                  *  *  * ***   *  * *      ** ** * *    ** * * **   *      **

GA2OX2_AT1G30040_pro500           CCA-AATAAGAAAATAAAAACAAAAACTCCACGCTGTATTT
PgGA2OX2_dpca1g060190.840_pro500  GTACGGTGCTCTGTTTCTTGCATTGGTGGCACC--------
                                    *   *       *     **       ***
```

**Supplementary Fig. S12. Alignment of the promoter regions of Arabidopsis *GA2OX2* and its putative pearl millet ortholog.**
Reciprocal BLASTP searches (e-value cutoff, 1e−20) were used to identify candidate pearl millet orthologs of Arabidopsis *GA2OX2* (AT1G30040) and dpca1g060190.840 was designated *PgGA2OX2*. The 500-bp sequences upstream of the predicted transcription start sites were aligned using ClustalW in MEGA11. TGAC motifs and their reverse complements (GTCA) are boxed. The Arabidopsis *GA2OX2* promoter sequence used as the probe in the gel-shift assay is highlighted in orange, and the sequence used as the competitor is underlined.

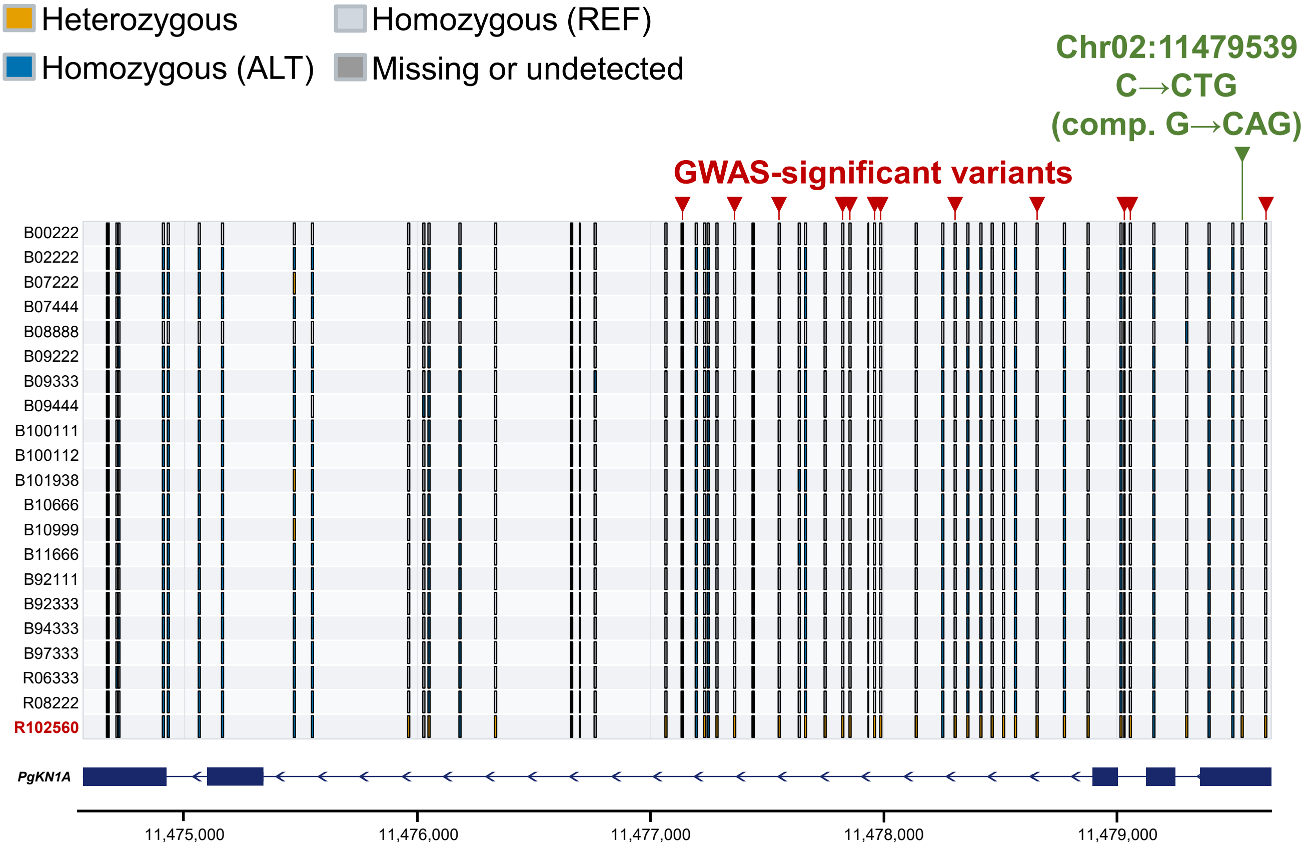


**Supplementary Fig. S13. Genotypic variation across the *PgKN1A* locus in 21 lines.** Genotypic variation across the PgKN1A locus was examined using a genotype dataset that retained missing calls, included SNPs and insertions/deletions (indels), and was not used for the GWAS. Each row represents an accession, and vertical rectangles indicate variant positions within *PgKN1A* (dpca2g094970.840; Chr02:11,474,565–11,479,663). Blue, orange, light gray, and gray rectangles represent homozygous alternate, heterozygous, homozygous reference, and missing genotypes, respectively. Red arrowheads indicate the 12 variants significantly associated with days to flowering in the GWAS performed using imputed genotypes ($P < 1.41e-5$). The green arrowhead marks a 2-bp insertion at Chr02:11,479,539 (C>CTG; reverse-complement representation, G>CAG), which was detected in the heterozygous state only in R102560 among the 21 lines and is predicted to cause a frameshift in *PgKN1A*.

**a**

```
PgKN1A                           ATGGATAACTTCGGGGATCTTGGCGGAGGCGGGAGCAGTGCTTCCAAGGCTTCCTGCTTGCAGCTTCCTTTGCTGCCGGCATCGTCAGCACAGGAGTTTC
PgKN1A-2                         ATGGATAACTTCGGGGATCTTGGTGGAGGCGGGAGCAGTGCTTCCAAGGCTTCCTGCTTGCAGCTTCCTTTGCTGCCGGCATCGTCAGCACAGGAGTTTC
Tift_dpca2g094970.840_predicted  ATGGATAACTTCGGGGATCTTGGCGGAGGCGGGAGCAGTGCTTCCAAGGCTTCCTGCTTGCAGCTTCCTTTGCTGCCGGCATCGTCAGCACAGGAGTTTC
B843_dpca2g104820.842_predicted  ATGGATAACTTCGGGGATCTTGGCGGAGGCGGGAGCAGTGCTTCCAAGGCTTCCTGCTTGCAGCTTCCTTTGCTGCCGGCATCGTCAGCACAGGAGTTTC
                                 *********************** ****************************************************************************
                                                         ▼ The CA insertion
PgKN1A                           CGTCACCAGACGGGCATCACCACA--GCTCAAGGCTCGCGCTGCAGCAGTTACTTGCTGTACCGTCGGTGGCGCAGCATAGCCACAAGAAGGACGGAGCC
PgKN1A-2                         CGTCACCAGACGGGCATCACCACACAGCTCAAGGCTCGCGCTGCAGCAGTTACTTGCTGTACCGTCGGTGGCGCAGCATAGCCACAAGAAGGACGGAGCC
Tift_dpca2g094970.840_predicted  CGTCACCAGACGGGCATCACCACA--GCTCAAGGCTCGCGCTGCAGCAGTTACTTGCTGTACCGTCTGTGGCGCAGCATAGCCACAAGAAGGACGGAGCC
B843_dpca2g104820.842_predicted  CGTCACCAGACGGGCATCACCACA--GCTCAAGGCTCGCGCTGCAGCAGTTACTTGCTGTACCGTCGGTGGCGCAGCATAGCCACAAGAAGGACGGAGCC
                                 ************************  **************************************** *********************************
                                                           ▼ A stop codon caused by the CA insertion
PgKN1A                           GTTTCGCAAGGAGAGATTTCGCCGGTAGATGCTGAGACCATCAAGGCCAAGATCATGTCGCACCCCCAATACTCGGCCCTCGTCGCTGCCTATTTGGACT
PgKN1A-2                         GTTTCGCAAGGAGAGATTTCGCCGGTAGATGCTGAGACCATCAAGGCCAAGATCATGTCGCACCCCCAGTACTCGGCCCTCGTCGCTGCCTATTTGGACT
Tift_dpca2g094970.840_predicted  GTTTCGCAAGGAGAGATTTCGCCGGTAGATGCTGAGACCATCAAGGCCAAGATCATGTCGCACCCCCAATACTCGGCCCTCGTCGCTGCCTATTTGGACT
B843_dpca2g104820.842_predicted  GTTTCGCAAGGAGAGATTTCGCCGGTAGATGCTGAGACCATCAAGGCCAAGATCATGTCGCACCCCCAGTACTCGGCCCTCGTCGCTGCCTATTTGGACT
                                 ******************************************************************** *******************************
                                                                                        ▲ Downstream in-frame start codon
PgKN1A                           GCCAAAAGGTTGGAGCGCCGCCGGATGTGTCGGATAGGCTCTCGGCCATGGCGGCAAAGCTGGACGCACAACCGGGGGCAAGCCATCGGCGGCACAAGCC
PgKN1A-2                         GCCAAAAGGTTGGAGCGCCGCCGGATGTGTCGGATAGGCTCTCGGCCATGGCGGCAAAGCTGGACGCACAACCGGGGGCAAGCCATCGGCGGCACAAGCC
Tift_dpca2g094970.840_predicted  GCCAAAAGGTTGGAGCGCCGCCGGATGTGTCGGATAGGCTCTCGGCCATGGCGGCAAAGCTGGACGCACAACCGGGGGCAAGCCATCGGCGGCACAAGCC
B843_dpca2g104820.842_predicted  GCCAAAAGGTTGGAGCGCCGCCGGATGTGTCGGATAGGCTCTCGGCCATGGCGGCAAAGCTGGACGCACAACCGGGGGCAAGCCATCGGCGGCACAAGCC
                                 ****************************************************************************************************

PgKN1A                           GACGCATCCTGACCCAGAGCTCGACCAGTTCATGGAGGCTTACTGCAACATGCTTGTGAAGTACCGGGAGGAGCTGGCGCGGCCGATCCAGGAAGCTGCG
PgKN1A-2                         GACGCATCCTGACCCAGAGCTCGACCAGTTCATGGAGGCTTACTGCAACATGCTTGTGAAGTACCGGGAGGAGCTGGCGCGGCCGATCCAGGAAGCTGCG
Tift_dpca2g094970.840_predicted  TACGCATCCTGACCCAGAGCTCGACCAGTTCATGGAGGCTTACTGCAACATGCTTGTGAAGTACCGGGAGGAGCTGGCGCGGCCGATCCAGGAAGCTGCG
B843_dpca2g104820.842_predicted  GACGCATCCTGACCCAGAGCTCGACCAGTTCATGGAGGCTTACTGCAACATGCTTGTGAAGTACCGGGAGGAGCTGGCGCGGCCGATCCAGGAAGCTGCG
                                  ***************************************************************************************************

PgKN1A                           GAGTTCTTCAAGAACGTGGGGAGGCAGCTCGATTCGATCACCGACAGTAGCTGTGAAGGCGCCGGGTCGTCCGAGGATGACCAGGACGCGAGCTGCCCTG
PgKN1A-2                         GAGTTCTTCAAGAACGTGGGGAGGCAGCTCGATTCGATCACCGACAGTAGCTGTGAAGGCGCCGGGTCGTCCGAGGATGACCAGGACGCGAGCTGCCCTG
Tift_dpca2g094970.840_predicted  GAGTTCTTCAAGAACGTGGGGAGGCAGCTCGATTCGATCACCGACAGTAGCTGTGAAGGCGCCGGGTCGTCCGAGGATGACCAGGACGCGAGCTGCCCTG
B843_dpca2g104820.842_predicted  GAGTTCTTCAAGAACGTGGGGAGGCAGCTCGATTCGATCACCGACAGTAGCTGTGAAGGCGCCGGGTCGTCCGAGGATGACCAGGACGCGAGCTGCCCTG
                                 ****************************************************************************************************

PgKN1A                           AAGGAATCGATCCCTGCGCCGAGGACAACGAGCTCAAGCATCAGCTCCTGAGGAAGTACGGCGGCTACCTGGGCGGCCTCCGACAGGAGTTCTCCAAGAG
PgKN1A-2                         AAGGAATCGATCCCTGCGCCGAGGACAACGAGCTCAAGCATCAGCTCCTGAGGAAGTACGGCGGCTACCTGGGCGGCCTCCGACAGGAGTTCTCCAAGAG
Tift_dpca2g094970.840_predicted  AAGGAATCGATCCCTGCGCCGAGGACAACGAGCTCAAGCATCAGCTCCTGAGGAAGTACGGCGGCTACCTGGGCGGCCTCCGACAGGAGTTCTCCAAGAG
B843_dpca2g104820.842_predicted  AAGGAATCGATCCCTGCGCCGAGGACAACGAGCTCAAGCATCAGCTCCTGAGGAAGTACGGCGGCTACCTGGGCGGCCTCCGACAGGAGTTCTCCAAGAG
                                 ****************************************************************************************************

PgKN1A                           GAAGAAGAAAGGGAAGCTCCCCAAGGAGGCCAGGCAGAAGCTCCTCCAATGGTGGGAGCTGCACTACAAGTGGCCCTACCCTTCTGAGATGGAGAAGATG
PgKN1A-2                         GAAGAAGAAAGGGAAGCTTCCCAAGGAGGCCAGGCAGAAGCTCCTCCAATGGTGGGAGCTGCACTACAAGTGGCCCTACCCTTCTGAGATGGAGAAGCTG
Tift_dpca2g094970.840_predicted  GAAGAAGAAAGGGAAGCTCCCCAAGGAGGCCAGGCAGAAGCTCCTCCAATGGTGGGAGCTGCACTACAAGTGGCCCTACCCTTCTGAGATGGAGAAGATG
B843_dpca2g104820.842_predicted  GAAGAAGAAAGGGAAGCTTCCCAAGGAGGCCAGGCAGAAGCTCCTCCAATGGTGGGAGCTGCACTACAAGTGGCCCTACCCTTCTGAGATGGAGAAGCTG
                                 ****************** ****************************************************************************** **

PgKN1A                           GCGCTGGCGGAGACGACGGGTCTGGACCAGAAGCAGATCAACAACTGGTTCATCAACCAGCGGAAGCGGCACTGGAAGCCGACATCGGAGGACATGCCGT
PgKN1A-2                         GCGCTGGCGGAGACGACGGGTCTGGACCAGAAGCAGATCAACAACTGGTTCATCAACCAGCGGAAGCGGCACTGGAAGCCGACATCGGAGGACATGCCGT
Tift_dpca2g094970.840_predicted  GCGCTGGCGGAGACGACGGGTCTGGACCAGAAGCAGATCAACAACTGGTTCATCAACCAGCGGAAGCGGCACTGGAAGCCGACATCGGAGGACATGCCGT
B843_dpca2g104820.842_predicted  GCGCTGGCGGAGACGACGGGTCTGGACCAGAAGCAGATCAACAACTGGTTCATCAACCAGCGGAAGCGGCACTGGAAGCCGACATCGGAGGACATGCCGT
                                 ****************************************************************************************************

PgKN1A                           TCGCGATGATGGAGGCGGCGGCGGCGGCGGGGGCAGGCGGGTTCCACGTCGTCCCGCAGGGCGCCGCGGCGGCGCTGTACATG----GCAGACAACAGGA
PgKN1A-2                         TCGCGATGATGGAGGCGGCGGCGGCGGCGGGGGCAGGCGGGTTCCACGTTGTCCCGCAGGGCGCCGCGGCGGCGCTGTACATG----GCAGACAACAGGA
Tift_dpca2g094970.840_predicted  TCGCGATGATGGAGGCGGCGGCGGCGGCGGGGGCAGGCGGGTTCCACGTCGTCCCGCAGGGCGCCGCGGCGGCGCTGTACATGCATGGCAGACAACAGGA
B843_dpca2g104820.842_predicted  TCGCGATGATGGAGGCGGCGGCGGCGGCGGGGGCAGGCGGGTTCCACGTCGTCCCGCAGGGCGCCGCGGCGGCGCTGTACATG----GCAGACAACAGGA
                                 ************************************************* *********************************    *************

PgKN1A                           CGGCGGCGTTCCTGGCGCCGGACGGCGTGTACCGGCTGGGGTCGTGACGGGCTCGCGTGCCACTGCTCCTAGCTGCTGCATGCAGGACGGCCAACAAATT
PgKN1A-2                         CGGCGGCGTTCCTGGCGCCGGACGGCGTGTACCGGCTGGGGTCGTGACGGGCTCGCGTGCCACTGCTCCTAGCTGCTGCATGCAGGACGGCCAACAAATT
Tift_dpca2g094970.840_predicted  CGGCGGCGTTCCTGGCGCCGGACGGCGTGTACCGGCTGGGGTCGTGACGGGCTCGCGTGCCACTGCTCCTAGCTGCTGCATGCAGGACGGCCAACAAATT
B843_dpca2g104820.842_predicted  CGGCGGCGTTCCTGGCGCCGGG-GTCGTGA----------------------------------------------------------------------
                                 *********************  * ****

PgKN1A                           AAAGTTGCTGGTCGATGGTGTTGGGGTGCGGTGATTCTTTGA
PgKN1A-2                         AAAGTTGCTGGTCGATGGTGTTGGGGTGCGGTGATTCTTTGA
Tift_dpca2g094970.840_predicted  AAAGTTGCTGGTCGATGGTGTTGGGGTGCGGTGATTCTTTGA
B843_dpca2g104820.842_predicted  ------------------------------------------
```

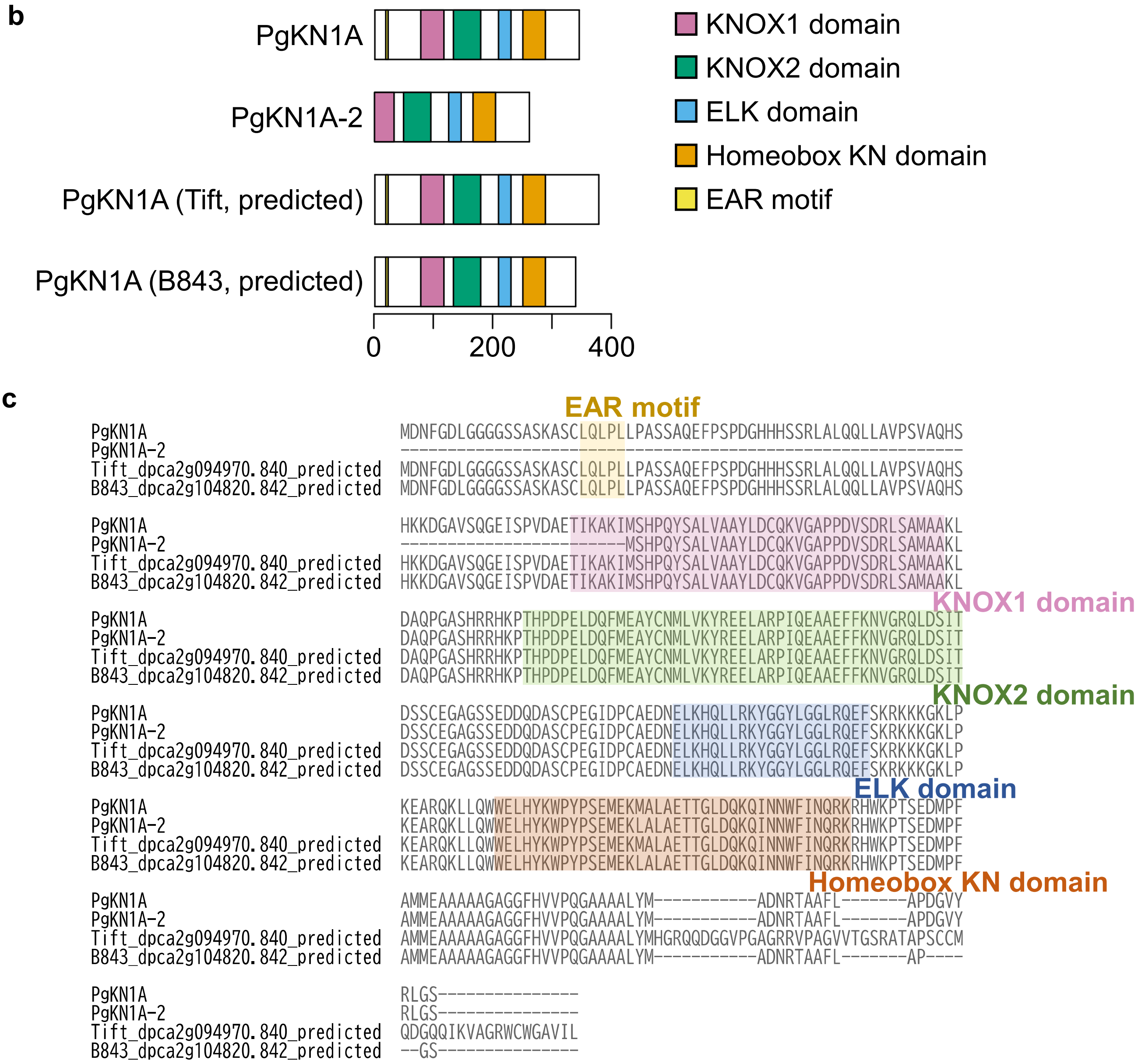



**Supplementary Fig. S14. Sequence comparison and domain organization of PgKN1A variants.**
(a) Nucleotide sequence alignment of *PgKN1A* cloned from B863, the *PgKN1A* coding sequence cloned from R102560 (*PgKN1A-2*), and the corresponding sequences predicted from the Tift (dpca2g094970.840) and B843 (dpca2g104820.842) reference genomes (Ramu et al., 2023). Sequences were aligned using ClustalW in MEGA11 (Thompson et al., 1994; Tamura et al., 2021). Red arrowheads indicate, from top to bottom, the CA insertion in *PgKN1A-2*, the resulting premature stop codon, and a putative downstream translation initiation codon. (b) Schematic representation of the domain organization of PgKN1A, PgKN1A-2, and the corresponding proteins predicted from the Tift and B843 reference genomes. The PgKN1A-2 protein sequence shown in (b) and (c) assumes translation initiation at the putative downstream start codon indicated in (a). Conserved domains were identified using NCBI Batch CD-Search, and putative EAR motifs were identified by manual inspection for the consensus sequences LxLxL and DLNxxP, where x denotes any amino acid. The scale is in amino acids. (c) Amino acid sequence alignment of the four PgKN1A variants shown in (b), generated using ClustalW in MEGA11. The putative EAR motif and the KNOX1, KNOX2, ELK, and homeobox KN domains are highlighted in yellow, pink, green, blue, and orange, respectively. The N-terminal EAR motif is conserved in PgKN1A and the proteins predicted from the Tift and B843 reference genomes but is absent from the predicted N-terminally truncated PgKN1A-2 protein.

**a**

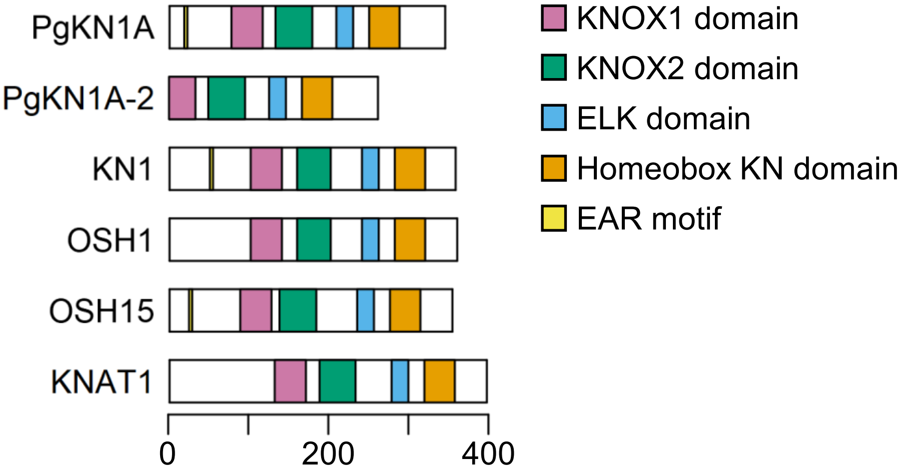


**b**

**EAR motif**

```
PgKN1A                --------------------------------------MDNFGDLGGGGSSAS-----KASCLQLPLLPASSAQEFPSPD
PgKN1A-2              --------------------------------------------------------------------------------
KN1_Zm00001eb055920   ----------------------------------MEEITQHFG-VGASSHGHGHGQHHHHHHHHHPWASSLSAVVAPLPP
OSH1_LOC_Os03g51690   ----------------------------------MEEISHHFGVVGASGVHGG----HQHQHHHHPWGSSLSAIVAPPPP
OSH15_LOC_Os07g03770  -------------------------------------MDQSFGNLGGGGGAGGSGKAAASSFLQLPLSTAAAATAY----
KNAT1_AT4G08150       MEEYQHDNSTTPQRVSFLYSPISSSNKNDNTSDTNNNNNNNNSSNYGPGYNNTNNNNHHHQHMLFPHMSSLLPQTTENCF

PgKN1A                ----------GHHHSSRLALQQLLAV-------PSVAQ----------HSHKKDGAVSQGEISPVDAETIKAKIMSHPQY
PgKN1A-2              --------------------------------------------------------------------------MSHPQY
KN1_Zm00001eb055920   Q---------PPSAGLPLTLNTVAATGNSGGSGNPVLQLANGGGLLDACVKAKEPSSSSP--YAGDVEAIKAKIISHPHY
OSH1_LOC_Os03g51690   PQLQQQQTQAGGMAHTPLTLNTAAAA-----VGNPVLQLANGS-LLDACGKAKEASASAS--YAADVEAIKAKIISHPHY
OSH15_LOC_Os07g03770  -------------YGTPLALHQAAAA-----AGPSQYHGHGHPHHGGGHHHSKHGGAGGGEISAAEAESIKAKIMAHPQY
KNAT1_AT4G08150       ----------RSDHDQPNNNNNPSVK-----SEASSSRINHYSMLMRAIHNTQEANNNNND-NVSDVEAMKAKIIAHPHY
```

**KNOX1 domain**

```
PgKN1A                SALVAAYLDCQKVGAPPDVSDRLSAMAAKLDAQPGASHRRHKPTHPDPELDQFMEAYCNMLVKYREELARPIQEAAEFFK
PgKN1A-2              SALVAAYLDCQKVGAPPDVSDRLSAMAAKLDAQPGASHRRHKPTHPDPELDQFMEAYCNMLVKYREELARPIQEAAEFFK
KN1_Zm00001eb055920   YSLLTAYLECNKVGAPPEVSARLTEIAQEVEARQRTALGGLAAAT-EPELDQFMEAYHEMLVKFREELTRPLQEAMEFMR
OSH1_LOC_Os03g51690   SSLLAAYLDCQKVGAPPEVAARLTAVAQDLELRQRTALGVLGAAT-EPELDQFMEAYHEMLVKYREELTRPLQEAMEFLR
OSH15_LOC_Os07g03770  SALLAAYLDCQKVGAPPEVLERLTATAAKLDARPP---GRHDAR--DPELDQFMEAYCNMLAKYREELTRPIDEAMEFLK
KNAT1_AT4G08150       STLLQAYLDCQKIGAPPDVVDRITAARQDFEARQQRSTPSVSASSRDPELDQFMEAYCDMLVKYREELTRPIQEAMEFIR
```

**KNOX2 domain**

```
PgKN1A                NVGRQLDSI----------------TDSSCEGAGSSEDDQD-ASC----PEGIDPCAEDNELKHQLLRKYGGYLGGLRQE
PgKN1A-2              NVGRQLDSI----------------TDSSCEGAGSSEDDQD-ASC----PEGIDPCAEDNELKHQLLRKYGGYLGGLRQE
KN1_Zm00001eb055920   RVESQLNSL-----------SISGRSLRNILSSGSSEEDQE-GSGGETELPEVDAHGVDQELKHHLLKKYSGYLSSLKQE
OSH1_LOC_Os03g51690   RVETQLNTL-----------SISGRSLRNILSSGSSEEDQE-GSGGETELPEIDAHGVDQELKHHLLKKYSGYLSSLKQE
OSH15_LOC_Os07g03770  RVESQLDTIAGGAHGGGAGSARLLLADGKSECVGSSEDDMD-PSGRENEPPEIDPRAEDKELKFQLLKKYSGYLSSLRQE
KNAT1_AT4G08150       RIESQLSML------CQSPIHILNNPDGKSDNMGSSDEEQENNSGGETELPEIDPRAEDRELKNHLLKKYSGYLSSLKQE
```

**ELK domain**

```
PgKN1A                FSKRKKKGKLPKEARQKLLQWWELHYKWPYPSEMEKMALAETTGLDQKQINNWFINQRKRHWKPTSEDMPFAMMEAAAAA
PgKN1A-2              FSKRKKKGKLPKEARQKLLQWWELHYKWPYPSEMEKLALAETTGLDQKQINNWFINQRKRHWKPTSEDMPFAMMEAAAAA
KN1_Zm00001eb055920   LSKKKKKGKLPKEARQQLLSWWDQHYKWPYPSETQKVALAESTGLDLKQINNWFINQRKRHWKP-SEEMHHLMMD-----
OSH1_LOC_Os03g51690   LSKKKKKGKLPKDARQQLLNWWELHYKWPYPSESQKVALAESTGLDLKQINNWFINQRKRHWKP-SDEMQFVMMD-----
OSH15_LOC_Os07g03770  FSKKKKKGKLPKEARQKLLHWWELHYKWPYPSETEKIALAESTGLDQKQINNWFINQRKRHWKP-SEDMPFVMME-----
KNAT1_AT4G08150       LSKKKKKGKLPKEARQKLLTWWELHYKWPYPSESEKVALAESTGLDQKQINNWFINQRKRHWKP-SEDMQFMVMD-----
```

**Homeobox KN domain**

```
PgKN1A                GAGGFHVVPQGAAAALYMADNRTAAFLAPDGVYRLGS
PgKN1A-2              GAGGFHVVPQGAAAALYMADNRTAAFLAPDGVYRLGS
KN1_Zm00001eb055920   ---GYH--TTN---AFYM----DGHFINDGGLYRLG-
OSH1_LOC_Os03g51690   ---GYH--PTN-AAAFYM----DGHFINDGGLYRLG-
OSH15_LOC_Os07g03770  ---GFH--PQN-AAALYM----DGPFMA-DGMYRLGS
KNAT1_AT4G08150       ---GLQ-HPHH--AALYM----DGHYMG-DGPYRLGP
```

**Supplementary Fig. S15. Sequence comparison and domain organization of PgKN1A homologs.**

(a) Schematic representation of the domain organization of PgKN1A and PgKN1A-2, maize KN1 (Zm00001eb055920), rice OSH1 (LOC_Os03g51690) and OSH15 (LOC_Os07g03770), and Arabidopsis KNAT1 (AT4G08150). The predicted PgKN1A-2 protein sequence assumes translation initiation at the putative downstream start codon indicated in Supplementary Fig. S14a. Conserved domains were identified using NCBI Batch CD-Search, and putative EAR motifs were identified by manual inspection for the consensus sequences LxLxL and DLNxxP, where x denotes any amino acid. The scale is in amino acids. (b) Amino acid sequence alignment of the proteins shown in (a), generated using ClustalW in MEGA11. The putative EAR motifs and the KNOX1, KNOX2, ELK, and homeobox KN domains are highlighted in yellow, pink, green, blue, and orange, respectively. Putative N-terminal EAR motifs were identified in PgKN1A, KN1, and OSH15, but not in PgKN1A-2, OSH1, or KNAT1.

**a**

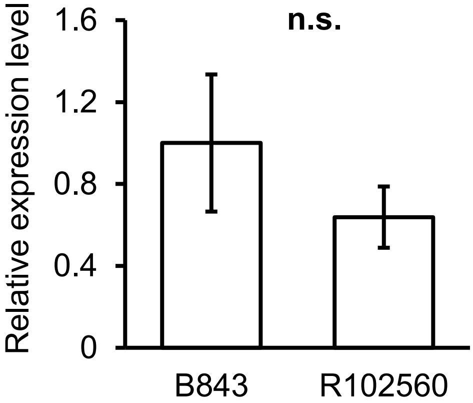


**b**

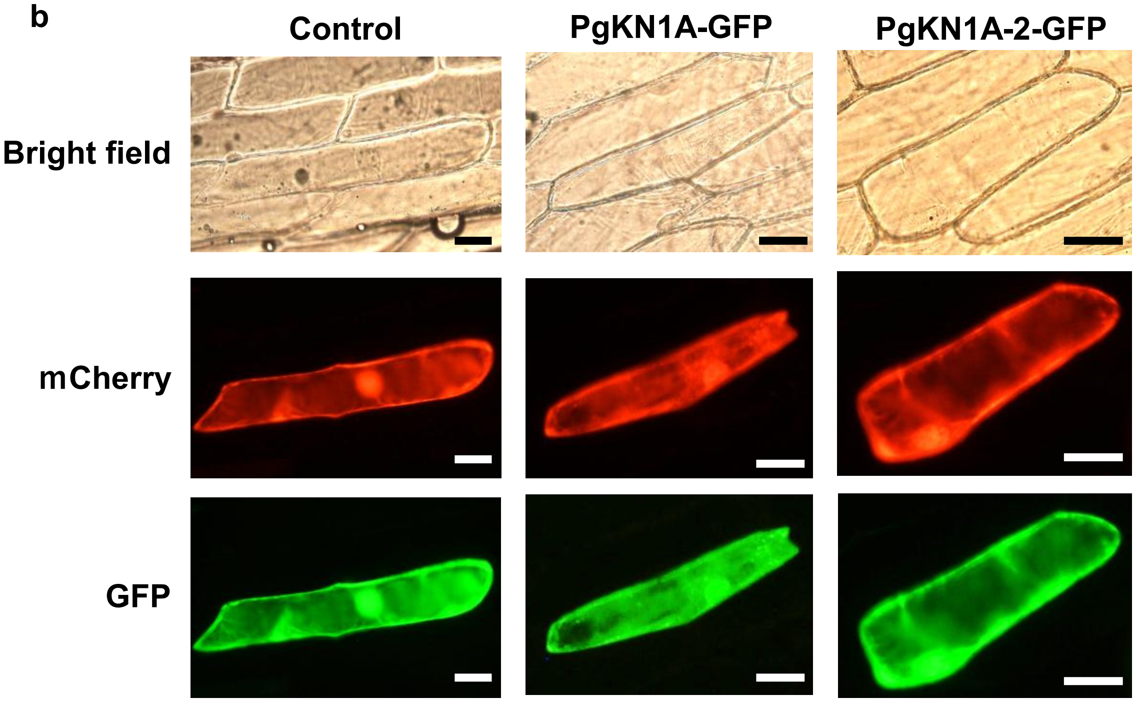


**Supplementary Fig. S16. Expression levels and subcellular localization of PgKN1A and PgKN1A-2.**

(a) Relative transcript levels of PgKN1A in stems of B843 and R102560 plants determined by qRT-PCR. R102560 plants homozygous for the *PgKN1A-2* allele were selected by genotyping. Expression levels were calculated using the comparative cycle threshold (Ct) method, with *PgEF1α* as the internal control gene. Data were obtained from three biological replicates ($n = 3$). Statistical significance was assessed using Welch's t-test ($P < 0.05$). n.s. indicates no significant difference. Values represent means ± SE. (b) Subcellular localization of PgKN1A and PgKN1A-2. PgKN1A and PgKN1A-2 were fused to GFP (PgKN1A-GFP and PgKN1A-2-GFP, respectively) and transiently expressed in onion epidermal cells together with mCherry. GFP alone was used as a control. Bright-field, mCherry fluorescence, and GFP fluorescence images are shown. Scale bars = 50 μm.

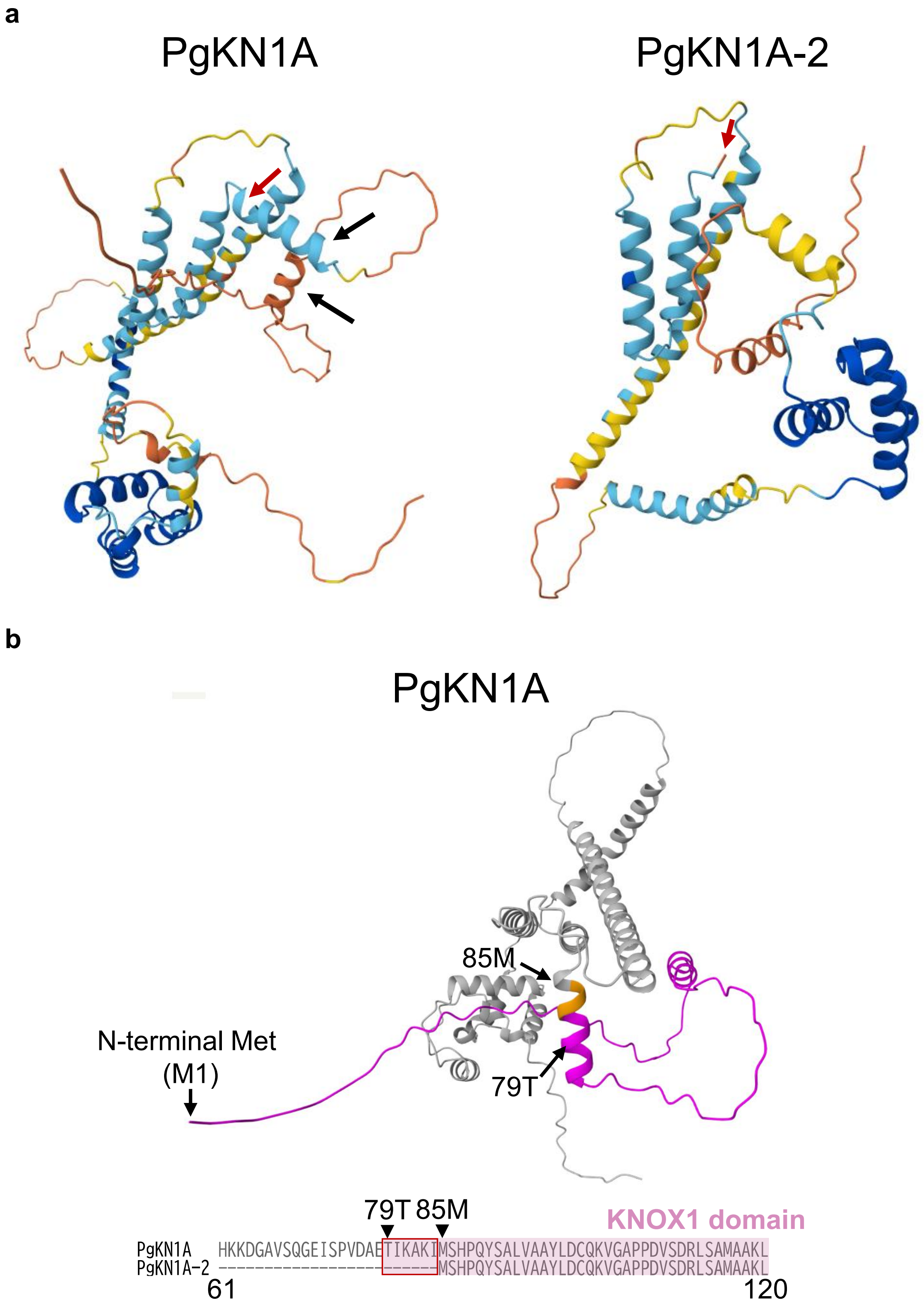


**Supplementary Fig. S17. Three-dimensional structures of PgKN1A and PgKN1A-2 predicted using AlphaFold 3.** (a) Comparison of the predicted structures of PgKN1A (left) and PgKN1A-2 (right). Red arrows indicate the predicted N-terminal methionine of PgKN1A-2 and the corresponding residue (Met85) in PgKN1A. Black arrows in the left panel indicate two N-terminal α-helices predicted to be absent from PgKN1A-2. (b) Predicted structure of full-length PgKN1A (upper panel) and amino acid sequence alignment of PgKN1A and PgKN1A-2 corresponding to residues 61–120 of PgKN1A (lower panel). In the upper panel, arrows indicate Met1, Thr79, and Met85. In the lower panel, residues within the predicted KNOX1 domain are shaded in pink. The red box indicates the six KNOX1 residues (Thr79–Ile84; TIKAKI) predicted to be absent from PgKN1A-2. These residues were predicted to form part of an α-helix in PgKN1A.
